# Itk deficiency reveals essential roles for IL-2 for metabolic reprogramming, effector function and global CD4^+^ T-cell activation

**DOI:** 10.64898/2026.12.14.773915

**Authors:** Zenia Kaul, Dominic Golec, Julio Gomez-Rodriguez, Xiaoliang Zhu, Avik Dutta, Tovah Markowitz, Yue Zhang, Hirofumi Shibata, Julie M. Reilley, Rafael J. Argüello, Naomi Taylor, Jinfang Zhu, Pamela L. Schwartzberg

## Abstract

IL-2 inducible T cell kinase (Itk) is critical for T-cell receptor (TCR)-induced activation of phospholipase-Cγ. However, consequences of Itk-deficiency remain incompletely understood. *Itk^−/-^* Th9 cells exhibit severe functional defects resulting from impaired production of IL-2, a cytokine with multiple functions in T cells. We found that *Itk^−/-^* Th9 cells exhibited impaired induction of genes regulating metabolism, decreased protein synthesis in vitro and in vivo, reduced activation of STAT5, mTORC1 and Myc pathways and increased dependence on mitochondrial respiration compared to WT cells. IL-2 supplementation restored expression of key metabolic genes in *Itk*^−/-^ Th9 cells, promoting glycolysis and increasing protein synthesis. Expression of either ca-STAT5 or c-Myc also improved metabolic activity in *Itk*^−/-^ Th9 cells, yet only ca-STAT5 restored IL-9 expression, highlighting distinct requirements for metabolic reprogramming and effector differentiation. ATAC-Seq revealed reduced accessibility at STAT5 binding sites in Itk-deficient Th9 cells. However, the most significant alterations in chromatin that were rescued by IL-2 affected AP-1 binding sites previously linked to T-cell activation by TCR plus co-stimulation. Together these results reveal that IL-2 integrates with TCR signaling both to support metabolic reprogramming, and to promote cellular programs required for T-cell activation and effector function.

## Introduction

Activation of T cells requires the integration of three main signal pathways emanating from the T cell receptor (TCR), costimulation, and cytokines ^1^. In addition, it has recently been recognized that nutrients provide a fourth signaling mechanism, which is essential for many features of T cell activation, including biomass production, expansion, proliferation and survival ^2^. Together, these pathways help establish functional outcomes of T cell stimulation, including cytokine production, migration and effector functions. How these pathways integrate to facilitate full T cell differentiation and sustain T cell functional responses remain important questions.

Stimulation of (naïve) T cell is initiated by signals from TCR plus costimulatory molecules, particularly CD28, which are essential for T cell activation. TCR stimulation also induces expression of cytokine receptors; in turn, cytokines generally help dictate or direct T cell functional outcomes. For CD4 cells this can include the differentiation into distinct cytokine-producing T helper cells, including Th1, Th2, Th17, Th9 and regulatory (Treg) populations that help shape immune responses ^3^. However, cytokines themselves can also influence T cell activation. Notably, IL-2, which plays key roles in lymphocyte differentiation ^3^, survival and proliferation, can rescue T cell responses under conditions of weak TCR signaling ^4, 5, 6^. Conversely, “stealing” of IL-2 by regulatory T cells has been shown both in vitro and in vivo to play a major role in suppressing T cells, particularly self-reactive cells ^7, 8^. These findings suggest that IL-2 is an important component of T cell responses. Indeed, a major effect of CD28 co-stimulation is supporting and amplifying expression of IL-2 ^9^. IL-2 is known to activate STAT5, PI3K, mTOR and MAPK pathways ^10, 11^, yet the contributions of IL-2 in different contexts are not fully understood ^10^.

Signaling from the TCR and costimulatory molecules also leads to the induction of metabolic pathways that are critical for T cell expansion, proliferation and survival. Naïve T cells are metabolically quiescent and rely on catabolic metabolism and oxidative phosphorylation (OXPHOS) for their energy needs ^12, 13^. Upon T cell receptor (TCR) activation, T cells undergo rapid metabolic reprogramming driven in part by induction of genes involved in anabolic metabolic pathways, and the upregulation of nutrient transporters on the surface of the cells, which increase the uptake of glucose, amino acids and lipids from the environment to support the increased energy demands associated with increased cell growth and division ^2, 12^. These changes are driven in part by activation of the mechanistic Target of Rapamycin (mTORC1), an ancient regulator of anabolic metabolism, and increased expression of transcription factors such as Myc, IRF4 and HIF-1a ^2, 14, 15, 16, 17^. As a result, activated T cells become more dependent on aerobic glycolysis for their energy needs ^2^. In turn, nutrients and downstream metabolites also act as signaling molecules. For example, leucine and other amino acids regulate activity of mTORC1 ^18^, mTORC1 increases c-Myc translation ^19^, and O-GlcNAcylation modification stabilizes c-Myc protein ^20^. Other metabolites contribute to histone and DNA modifications required for the chromatin remodeling initiated by T cell activation ^21^. While TCR and co-stimulation signals play a major role in the induction of these changes, IL-2 via its activation of STAT5 and Myc, also promotes T cell metabolic pathways, including support of protein translation ^11, 22, 23, 24, 25^. Thus, TCR, co-stimulation, cytokine production and metabolism are tightly linked to cellular function of effector T cells. The integration of these different pathways is critical for T cell functional outcomes; how these pathways intersect and potentiate T cell activation are important questions.

The Tec family kinase Itk is an integral part of T cell receptor signaling that is required for phosphorylation and full activation of phospholipase C-gamma1 (PLCγ1) ^26, 27, 28^. In turn, the products of PLCγ1, IP_3_ and Diacylglycerol, initiate downstream Ca^2+^ mobilization as well as Ras and PKCθ-mediated pathways required for nuclear translocation of NFAT and NFκB, and expression and activation of AP-1 transcription factors ^29^. Itk also participates in regulation of the actin cytoskeleton and contributes to activation of PI3K and mechanistic target of rapamycin complex 1 (mTORC1) pathways ^30, 31, 32, 33^, as well as activation of SRF and IRF4 transcription factors ^34, 35^. Accordingly, Itk-deficient cells show impaired induction of IL-2 and differentiation of effector cytokine-expressing T helper cell populations, including Th2, Th17 and Th9 cells, while increasing differentiation of Tregs ^29, 30, 32, 36, 37, 38^. The key role of Itk in multiple T helper lineages, has made it an intriguing therapeutic target, particularly for allergic and autoimmune disease ^39^.

Among the defects in cytokine expression in Itk-deficient CD4 cells, we found that Th9 differentiation is the most severely impaired ^36^. IL-9 is a cytokine involved in multiple settings of inflammation, including asthma, inflammatory bowel disease (IBD) and experimental autoimmune encephalitis (EAE), as well as anti-tumor immunity ^40^. We previously linked this phenotype to a marked defect in the expression of IL-2 and impaired activation of STAT5 ^36^, which binds to the *Il9* promoter and is essential for *Il9* expression ^41^. Given the profound defects in Itk-deficient Th9 cells, we reasoned that Th9 differentiation could be used as a system to further evaluate effects of Itk on T cell activation, and mechanisms by which IL-2 rescues defects resulting from impaired TCR signaling. We found that Itk-deficient cells differentiated under Th9 conditions show major defects in the expression of anabolic machinery, with impaired expression of nutrient transporters, metabolic enzymes, and ribosomal components associated with decreased expression of Myc and activation of mTORC1. Accordingly, Itk-deficient Th9 cells showed a profound defect in protein synthesis, as well as decreased glycolysis and increased dependence on oxidative phosphorylation. IL-2 rescued these defects, restoring both glycolytic capacity and protein synthesis, highlighting the key role of IL-2 in maintaining metabolic fitness of CD4 T cells. Metabolic rescue was also achieved by retroviral expression of either constitutively activated STAT5 (caSTAT5) or c-Myc, two key transcription factors induced by IL-2, yet only caSTAT5 improved expression of IL-9, uncoupling IL-2 function in cytokine production and metabolism. Surprisingly, evaluation of global chromatin architecture by ATAC-seq indicated that the most significant differentially marked areas of chromatin that were rescued by IL-2 in Itk-deficient cells were defined by binding sites for AP-1 family members, mirroring changes that have been previously described as the major changes induced by TCR and CD28 costimulation ^42, 43^. Moreover, MEK-inhibition, but not treatment with the calcineurin inhibitor FK506 prevented IL-2-mediated rescue of expression of IL-9, Myc and nutrient transporters. These results suggest IL-2 promotes multiple pathways in Th9 effector cells, including cytokine regulation, maintenance of metabolic fitness, and direct potentiation of TCR/CD28-induced pathways, providing insight into both the effects of Itk signaling on T cells and the mechanisms by which IL-2 complements and sustains weak T cell activation.

## Results

### Loss of Itk affects proliferation, survival, and effector function in Th9 cells

We previously found that naïve CD4^+^ T cells from mice deficient in Itk (*Itk^−/-^*) show markedly impaired expression of IL-9 under Th9-inducing conditions (Figure 1a). This defect was the most profound we have observed for effector cytokine production, and was associated with impaired expression of IL-2 (Supplementary Figure 1a) ^36^, which is required for IL-9 expression ^44^; inclusion of exogenous IL-2 in Th9-inducing media fully rescued IL-9 expression in Itk-deficient CD4 cells (Figure 1a-b). Defects in IL-9 expression were not secondary to altered development, as that an Itk conditional mutant that deleted Itk in mature single positive T cells also showed impaired IL-9 expression ^45^, which could be improved by addition of IL-2 (Supplementary Figure 1b). Similarly, inhibition of Itk kinase activity impaired Th9 differentiation of WT murine and control human cells treated with an Itk inhibitor ^45^. The profound defects in IL-9 production in Itk-deficient Th9 cells and their complete dependence on IL-2, suggested this system could be used to dissect effects of Itk-deficiency on T cell activation and how IL-2 complements suboptimal TCR stimulation.

**Figure 1:**
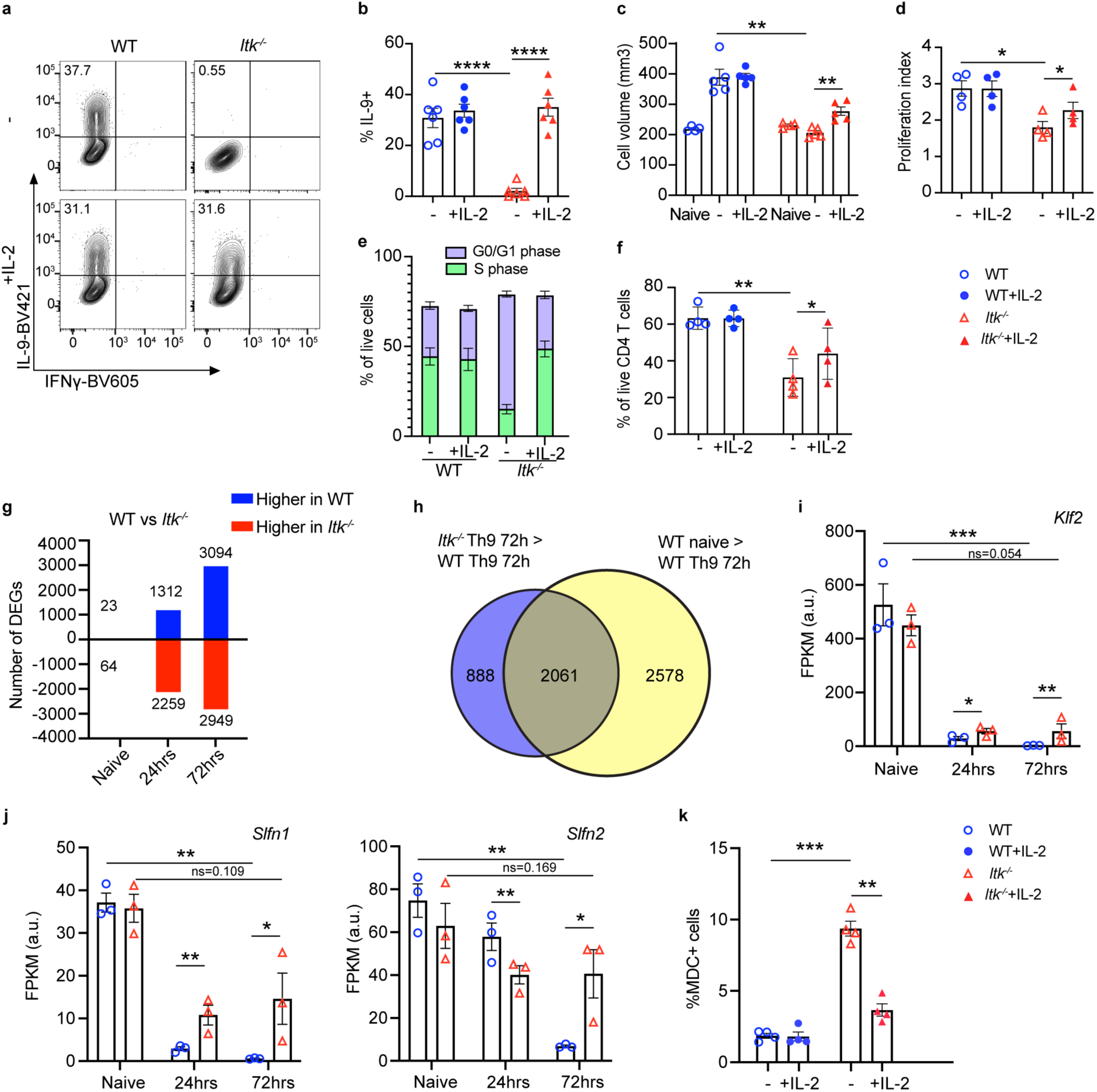
Loss of Itk reduces proliferation, survival, and effector function in Th9 cells. Naïve CD4^+^ T cells from WT and Itk-deficient (Itk-KO) were activated with αCD3 + αCD28 in the presence of WT T-depleted APCs under Th9-polarizing conditions (TGF-β + IL-4 + TL1A + αIL-12 + αIFNγ) for 72 h in the presence or absence of exogenous hIL-2. (a) Representative flow cytometry plots showing IL-9 staining in Th9-polarized live CD4^+^ T cells. (b) Summary histograms of the percentage of IL-9-expressing cells in Th9-polarized live CD4^+^ T cells. n = 6 for each group, from 6 independent experiments. (c) Histograms showing cell volume of naïve and activated (-/+ IL-2) Th9-polarized live CD4^+^ T cells. Cell volume was calculated from the cell diameters measured using a Vi-Cell Blu counter. n = 5 for each group, from 5 independent experiments. (d) Histograms showing proliferation index of Th9-polarized live CTV labeled CD4^+^ T cells as calculated using FlowJo’s proliferation modeling tool. n = 4 for each group, from 4 independent experiments. (e) Histograms showing percentage of Th9-polarized live CD4^+^ T cells in S and G0/G1 phase of cell cycle. n = 4 for each group, from 4 independent experiments, representative example shown in Supplemental Fig 1d. (f) Histograms showing percentage of Th9-polarized live CD4^+^ T cells. n = 4 for each group, from 4 independent experiments. (g) and (h) Naïve CD4^+^ T cells from WT and Itk-deficient (Itk-KO) mice were polarized under Th9 conditions (+/-IL-2) and evaluated by RNA-seq at 0, 24 and 72 h +/- IL-2 (n = 3/timepoint). (g) Number of differentially expressed genes (DEGs) between WT and Itk-deficient cells at indicated time points. Blue: DEGs higher in WT; Red: DEGs higher in Itk-deficient cells. (h) Venn diagram of specific, and common DEGs that are higher in Itk-deficient (*Itk^-/-^*) Th9 72 h versus WT Th9 72 h compared to DEGs that are higher in WT naïve versus WT 72 h (i.e. repressed in WT Th9 cells). (i) and (j) Histograms showing FPKM values, from RNA-seq data, of quiescent associated genes *Klf 2, and Slfn1, 2* in Th9-polarized live CD4^+^ T cells at indicated time points (n = 3). (k) Histograms showing % of MDC+ (monodansylcadaverine) autophagic cells in Th9-polarized live CD4^+^ T cells (72h +/- IL-2). n = 4 for each group, from 4 independent experiments. Statistical comparisons were made using normal unpaired and ratio paired T tests. \**P* < 0.05, \*\**P* < 0.01, \*\*\**P* < 0.001, \*\*\*\**P* < 0.0001.

Examination of phenotypes of naïve CD4^+^ T cells differentiated under Th9 conditions revealed that Itk-deficient Th9 cells were smaller, resembling naïve CD4^+^ T cells (Figure 1c), and less proliferative (Figure 1d) with impaired entry into S phase (Figure 1e and Supplementary Figure 1c) and decreased cell numbers compared to WT Th9 cells (Figure 1f). However, while rescue of IL-9 expression by addition of IL-2 was nearly complete, improvement of proliferation and survival was only partial, at least at 72h.

Expression of IL2Ra (CD25), the alpha-chain of the high affinity IL-2 receptor, is induced on T cells in response to initial TCR stimulation and amplified and maintained by IL-2/STAT5 activation ^46^. Consistent with their defects, Itk-deficient Th9 cells had lower surface expression of CD25 and lower phosphorylation/activation of STAT5 at 72hrs, both of which were rescued with addition of IL-2 (Supplementary Figure 1d). Although IL-2 signaling is most efficient when CD25 is expressed, high concentrations of IL-2 can signal via the IL-2 beta and common gamma chain in the absence of CD25 ^11^. We observed partial rescue of IL-9 expression at 10 International units (IU)/ml IL-2, but full rescue required 30 or more IU/ml IL-2 (Supplementary Figure 1e). Evaluation of differentiation over time indicated that IL-9 production peaked in WT at 3 days post-differentiation. While IL-9, CD25 and pSTAT5 were observed at 24h in Itk-deficient cells, expression of CD25 and IL-9 failed to increase after 24h unless exogenous IL-2 was included, which also significantly increased phosphorylation of STAT5. (Supplementary Figure 1f-h). Thus, IL-2 supported both the differentiation and proliferation of Itk-deficient CD4^+^ T cells.

### Alterations in Gene Expression in Itk-deficient Th9 cells

To understand how impaired T cell signaling affects Th9 differentiation and the rescue of defects by IL-2, we evaluated gene expression by RNA-seq of CD4 cells from WT and Itk-deficient mice differentiated under Th9 conditions in the absence and presence of IL-2 (Supplemental Table 1). We evaluated naïve cells, cells stimulated for 24h—prior to the major effects of IL-2, and 72h when Itk-deficient cells showed major defects.

Although relatively few differentially expressed genes (DEGs) were seen in sorted naïve CD4 cells from WT and Itk-deficient cells (23 genes were expressed lower in *Itk^−/-^* relative to WT and 64 genes were higher), by 24 h 1312 genes were more highly expressed in WT cells and 2259 genes were more highly expressed in Itk-deficient cells (Figure 1g). By 72h, we saw further increases in the numbers of DEGs, with 3094 genes showing higher expression in WT and 2949 genes showing higher expression in Itk-deficient Th9 cells. Notably, many DEGs that were increased in Itk-deficient relative to WT Th9 cells at 72hrs overlapped with genes that were repressed by T cell activation (i.e. genes that were downregulated in WT Th9 relative to naive cells, Figure 1h). These included multiple genes associated with quiescence, including *Klf2* and *Klf3* (Figure 1i and Supplementary Figure 2a) members of the Schlafen (*Slfn*) family of genes (Figure 1j and Supplementary Figure 2b), and *Pten* (Supplementary Figure 2c), all of which have higher expression in naïve compared to activated WT T cells. Further evaluation indicated that some of these genes were initially downregulated in Itk-deficient cells at 24h but then failed to be further repressed (e.g. *Slfn1*, *Slfn2*, *Klf3* and *Pten*). Pathway analyses revealed that genes associated with autophagy, which is turned off by TCR stimulation ^47^, were expressed at higher levels in Itk-deficient cells (Supplementary Figure 2d). Accordingly, Itk-deficient Th9 cells displayed increased autophagy, as measured by evaluation of MDC (monodansylcadaverine), a fluorescent dye that has been optimized to stain autophagic vacuoles and autophagosomes ^48^, and this was repressed by addition of IL-2 (Figure 1k).

In contrast, evaluation of differentially expressed genes that were higher in WT vs Itk-deficient cells at 72h revealed that many genes fell into KEGG (Kyoto Encyclopedia of Genes and Genomes) pathways affecting metabolism (Figure 2a). These included impaired induction of genes associated with glucose, carbon metabolism, amino acid biosynthesis and protein synthesis. *Slfn2* has been shown to suppress sterol metabolism ^49^, we also saw reduced pathways associated with cholesterol biosynthesis in Itk-deficient cells. Gene set enrichment analyses (GSEA)^50^ supported these findings, with highly significant differences in genes affecting multiple metabolic pathways (Figure 2b and Supplementary Figure 3a). Together, these data suggested that loss of Itk was associated with profound dampening of anabolic pathways.

**Figure 2:**
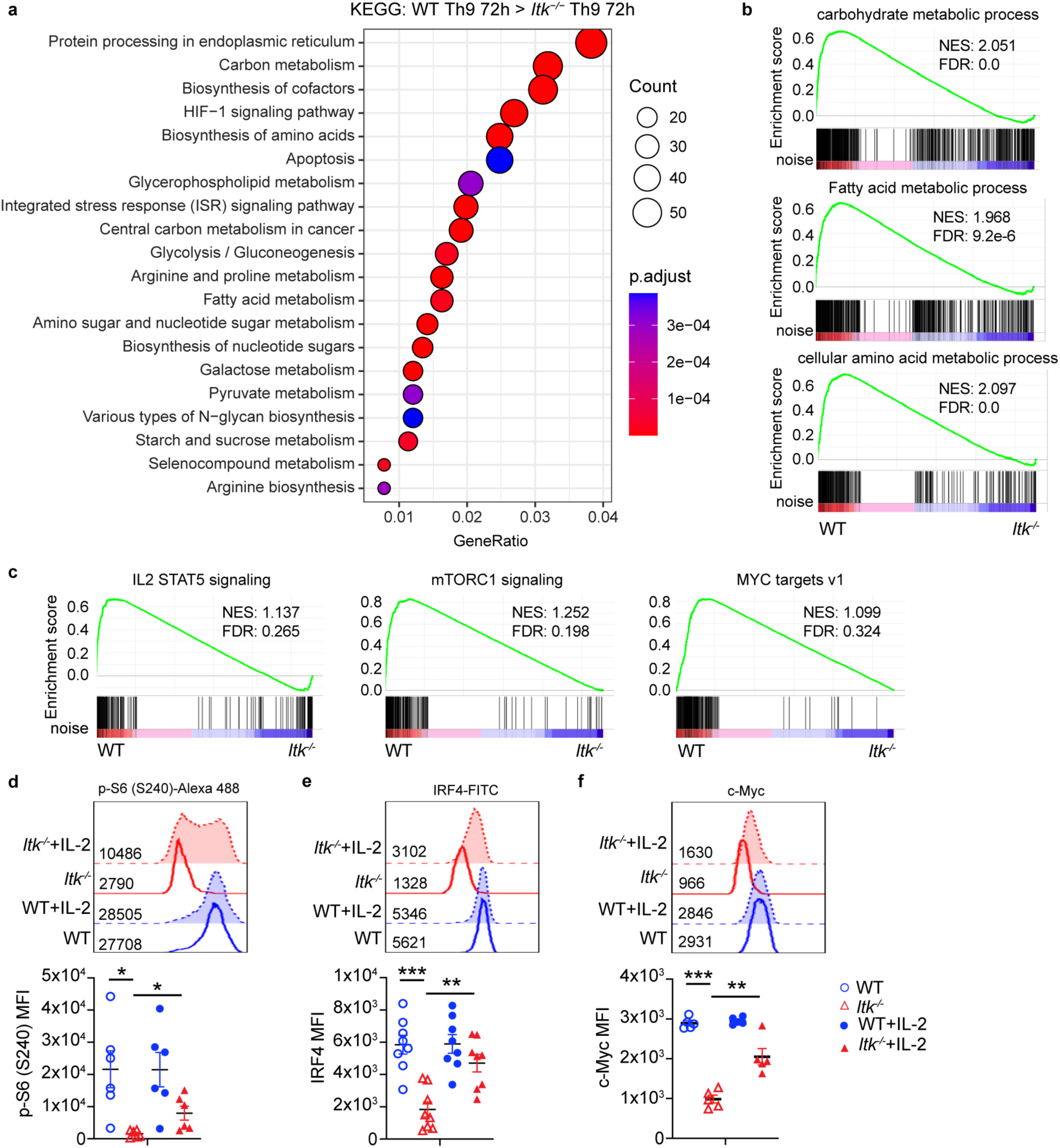
Genes affecting multiple metabolic pathways are poorly expressed in Itk-deficient Th9 cells. (a) DEGs that were higher in WT versus *Itk^−/-^* 72 h Th9 cells were used as input for pathway enrichment analysis performed using Kyoto Encyclopedia of Genes and Genomes (KEGG) database. The top 20 enriched pathways are shown. (b-c) DEGs that were higher in WT 72 h versus Itk-deficient 72 h Th9 cells were used as input for enriched pathways using Gene Set Enrichment Analysis (GSEA). Representative GSEA of genes affecting metabolic (b) and signaling pathways (c). (d-f) Naïve CD4^+^ T cells from WT and Itk-deficient mice were polarized under Th9 conditions (+/-IL-2) for 72 h. Upper panel: Representative flow cytometry plots showing MFI of p-S6 (S240) (d), IRF4 (e) and c-Myc (f) staining in Th9-polarized live CD4^+^ T cells. Lower Panel: Summary histograms showing MFI of p-S6 (Serine 240), IRF4 and c-Myc in Th9-polarized live CD4^+^ T cells. n = 6-8 for each group, from 6-8 independent experiments. Statistical comparisons were made using normal unpaired T tests. \**P* < 0.05, \*\**P* < 0.01, \*\*\**P* < 0.001.

GSEA further revealed that IL-2/STAT5 pathways, as well as those driven by mTORC1 and Myc, were repressed in Itk-deficient cells, (Figure 2c). Accordingly, profound defects in Rapamycin-sensitive phosphorylation of S6, a downstream readout of mTORC1 activation ^51^ (Figure 2d) and decreased expression of *Hif1a*, encoding a transcription factor induced by mTORC1 that drives expression of multiple genes encoding glycolytic enzymes (Supplementary Figure 3b) ^14, 52^ were observed in *Itk^−/-^* Th9 cells compared to WT controls. We also saw marked decreases in expression of IRF4 and Myc (Figure 2e & f). Both mTORC1 and Myc are important for cell size and blastogenesis, consistent with the decreased cell size observed in Itk-deficient Th9 cells. Thus, loss of Itk leads to a profound impairment in pathways associated with metabolic adaptation to T-cell stimulation.

### Rescue of metabolic pathways by IL-2 in Itk-deficient Th9 cells

We then evaluated how IL-2 altered gene expression in Itk-deficient Th9 cells. Culture in the presence of IL-2 for 72h led to a large number of DEGs, with 2576 genes induced and 2777 genes repressed in Itk-deficient cells (Supplementary Figure 3c). Principal component analysis (PCA) analyses confirmed a closer proximity of Itk-deficient cells cultured with IL-2 to WT Th9 cells (Supplementary Figure 3d). Notably, IL-2 resulted in a strong enrichment of biosynthetic and metabolic pathways in DEGs enriched in Itk-deficient cells at 72hrs after IL-2 addition as seen by enrichment of Gene ontology (GO) pathways and GSEA (Figure 3a and b). Furthermore, of the genes with expression increased by IL-2, 2029 (79%) of them overlapped with genes that were expressed higher in WT than Itk-deficient Th9 cells (Figure 3c), many of which encoded proteins involved in metabolic processes (Figure 3d). Analyses of individual genes involved in major metabolic pathways, confirmed IL-2-mediated rescue of genes affecting glycolysis and glutaminolysis, as well as cholesterol and polyamine biosynthesis pathways (Figure 3e-g, Supplementary Figure 3e). While some genes showed lower expression at 24h in Itk-deficient cells compared to WT, particularly in cholesterol biosynthesis and glutaminolysis pathways (Figure 3e-g, Supplementary Figure 3e), the largest defects were seen at 72h, consistent with the idea that Itk-deficient cells were not able to fully activate and maintain expression of genes inducing metabolic changes in the absence of IL-2.

**Figure 3:**
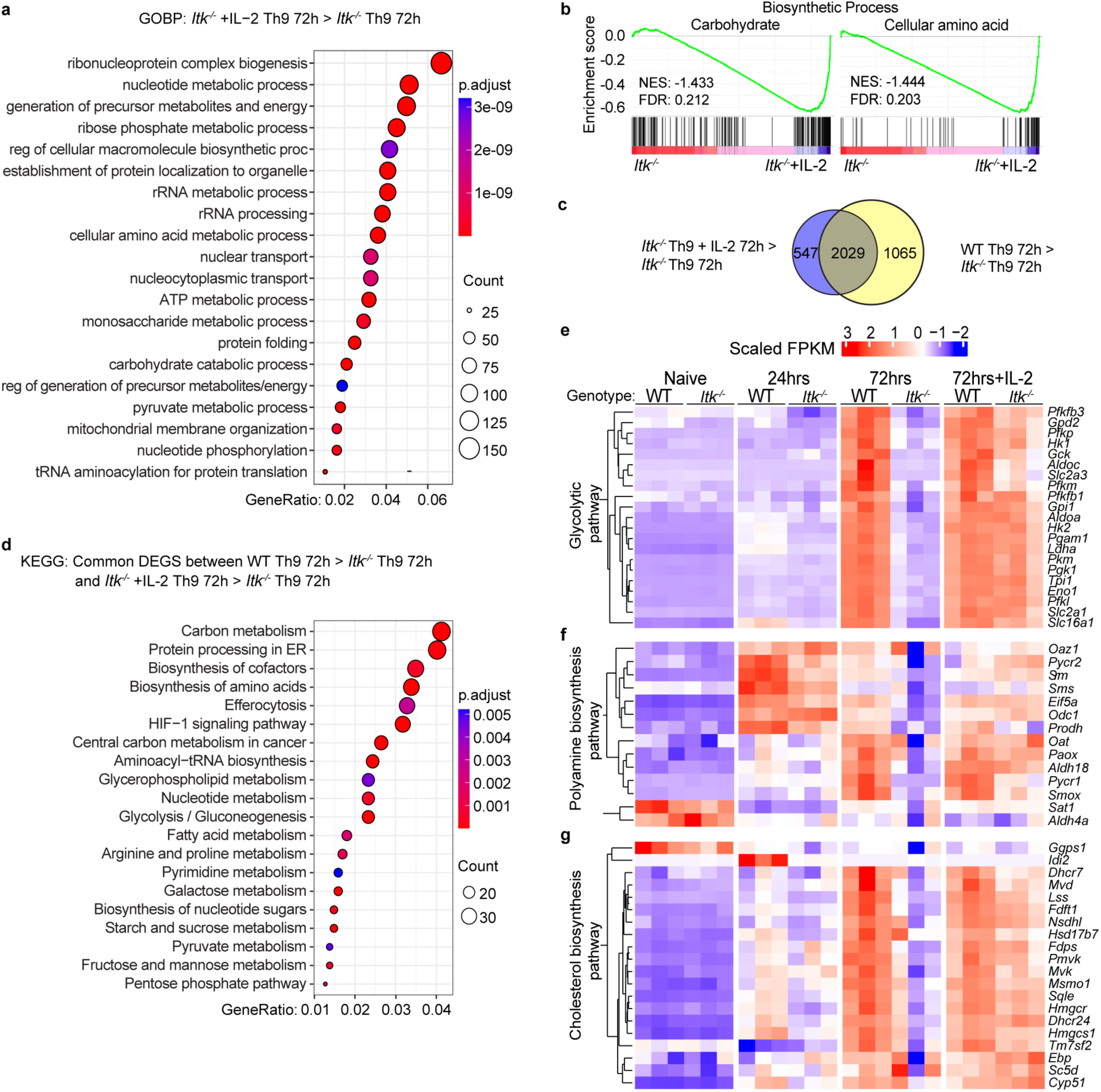
IL-2 rescues expression of genes regulating metabolic pathways in Itk-deficient Th9 cells. (a) DEGs that were higher in Itk-deficient +IL-2 versus Itk-deficient 72 h Th9 cells were used as input for pathway enrichment analysis performed using Gene Ontology Biological Process (GO BP) database. The top 20 enriched pathways are shown here. (b) DEGs that were lower in Itk-deficient 72 h versus Itk-deficient +IL-2 72 h Th9 cells were used as input to look for enriched pathways using Gene Set Enrichment Analysis (GSEA). Two representative pathways are shown. (c) Venn diagram of specific, and common DEGs that are higher in WT 72 h versus Itk-deficient 72 h Th9 cells compared to DEGs that are higher in Itk-deficient +IL-2 72 h versus Itk-deficient 72 h Th9 cells. (d) The common DEGs (2029) from Fig. 3c were used as input for pathway enrichment analysis performed using KEGG database. The top 20 enriched pathways are shown; most were metabolic or biosynthetic pathways. (e-g) Heatmap (scaled FPKM) showing expression of genes involved in several altered metabolic pathways in WT and Itk-deficient live CD4^+^ T cells (+/-IL-2) during Th9 differentiation (naive, 24 and 72 h) (n=3). Representative genes from Glycolytic (e); Polyamine biosynthetic (f); and Cholesterol biosynthetic (g) pathways are shown.

To probe these metabolic differences, we evaluated expression of nutrient transporters which are critical for providing building blocks for cell expansion and T cell activation. Itk-deficient Th9 cells showed decreased expression of *Slc2a1* encoding the major glucose transporter, Glut1, compared to WT cells; decreased expression of total Glut1 was confirmed at the protein level (Supplementary Figure 4a & b). Similarly, decreased expression of CD98/LAT1, a heterodimeric component of neutral amino acid transporters encoded by *Slc3a2* and members of the *SLc7a* family, and CD71, the transferrin receptor, were observed at both the mRNA and protein level (Supplementary Figure 4c-f). These defects in Itk-deficient cells relative to WT cells were either largely or partially rescued by inclusion of IL-2 (Supplementary Figure 4a-f). Accordingly, uptake of 2-NBDG, a glucose analogue, and binding of bodipy-C12, a reflection of lipid uptake, were reduced in Itk-deficient cells relative to WT. Again, these were significantly improved by culture in IL-2 (Supplementary Figure 4g and h).

The expression of many nutrient transporters is known to be dependent on Myc, which along with IRF4 and HIF-1a regulate expression of genes required for glycolytic and other metabolic pathways upon activation. Consistent with these observations, expression of IRF4, Myc and *Hif1a* were all increased in Itk-deficient cells upon addition of IL-2 (Figure 2e & f and Supplementary Figure 3b). Activation of mTORC1, as evidenced by phosphorylation of S6 was also increased by culture in IL-2 (Figure 2d).

Time course analyses of gene and protein expression revealed that Itk-deficient cells initially resembled WT cells for many readouts (Figure 3e-g and Supplementary Figure 5a-f). However, WT cells amplified expression of Myc, IRF4, and nutrient transporters, while Itk-deficient cells failed to increase or maintain expression of these proteins. In contrast, addition of IL-2 increased expression of Myc, IRF4 and nutrient transporters significantly over time in Itk-deficient Th9 cells (Supplementary Figure 5a-f). Similar results were seen for pS6. Together, these results suggest that Itk-deficient cells fail to increase and maintain expression of key metabolic factors in the absence of IL-2 and that this is associated with defects in expression of Myc and IRF4, and activation of mTORC1.

### Defective protein synthesis in the absence of Itk

Among the DEGs in Itk-deficient Th9 cells that were increased by IL-2, were many genes associated with ribosomal biogenesis, tRNA aminoacylation and ribonucleoprotein complex biogenesis, consistent with a defect in protein translation in Itk-deficient Th9 cells (Figure 3a and Supplementary Figure 6a). To evaluate the consequences of these changes, we examined protein synthesis by measuring puromycin incorporation using either the puromycin analogue, O-propargyl-puromycin (OPP) and Click-iT chemistry, or an antibody against puromycin. Itk-deficient and WT naïve CD4^+^ T cells had similar levels of OPP incorporation (Supplementary Figure 6b-c). However, Itk-deficient Th9 cells showed greatly reduced OPP incorporation compared to WT (Figure 4a). Similarly, Itk-deficient cells showed impaired puromycin incorporation in-vivo in response to sensitization with Papain (Supplementary Figure 6d), a Th2 airway hypersensitivity model that also induces Th9 responses, which are impaired in the absence of Itk ^36^. Thus, Itk-deficient cells show defective protein synthesis both in vitro and in vivo.

**Figure 4:**
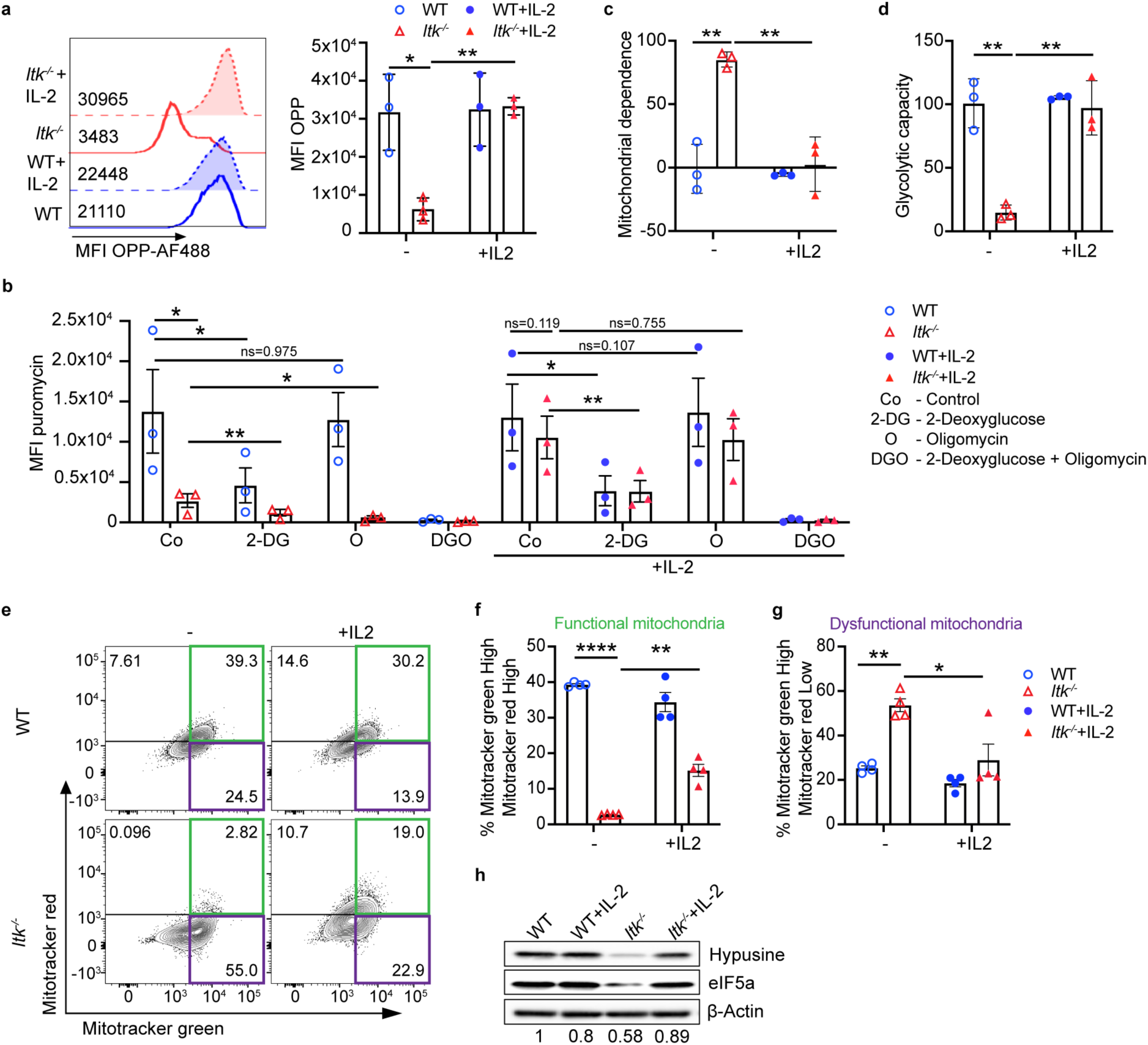
Protein synthesis and glycolytic capacity are compromised in Itk-deficient Th9 cells. Naïve CD4^+^ T cells from WT and Itk-deficient mice were polarized under Th9 conditions (+/- IL-2) for 72 h. (a) Left: Representative flow cytometry plot showing MFI of O-Propargyl-Puromycin (OPP) incorporation in Th9-polarized live CD4^+^ T cells, as detected by Click-it chemistry and flow cytometry. Blue: WT Th9 cells; Blue filled: WT+IL-2 Th9 cells; Red: *Itk^−/-^* Th9 cells; Red filled: *Itk^−/-^+*IL-2 Th9 cells. Right: Histogram showing MFI of OPP incorporation in Th9-polarized live CD4^+^ T cells. n = 3 for each group, from 3 independent experiments. (b) Summary histogram of SCENITH metabolic assay showing MFI of puromycin incorporation for Th9-polarized live CD4^+^ T cells from WT and Itk-deficient mice (+/-IL-2). Assay was performed by treating the cells with or without inhibitors (Co: Control [no inhibitors]; 2-DG: 2-Deoxyglucose; O: Oligomycin; DGO: both 2-Deoxy glucose and Oligomycin), for 15 min, followed by 30 min incubation with puromycin reagent at 37 °C. (c) Histogram showing mitochondrial dependence of WT and Itk-deficient Th9-polarized live CD4^+^ T cells (-/+ IL-2). Mitochondrial dependence was calculated using MFI of puromycin under different treatments: [100*{(MFI of Control-MFI of Oligomycin)/(MFI of Control-MFI of Deoxyglucose+Oligomycin)}]. (d) Histogram showing glycolytic capacity of WT and Itk-deficient Th9-polarized live CD4^+^ T cells (-/+ IL-2). Glycolytic capacity was measured as [100-Mitochondrial dependence]. n = 3 for each group, from 3 independent experiments for data in b-d. (e) Representative flow cytometry plot showing staining of functional mitochondria in green box (mitotracker green^hi^ and mitotracker red^hi^) and dysfunctional mitochondria in purple box (mitotracker green^hi^ and mitotracker red^lo^) in Th9-polarized live CD4^+^ T cells (-/+ IL-2). (f-g) Representative histograms showing functional (f) and dysfunctional mitochondria (g), in Th9-polarized live CD4^+^ T cells (-/+ IL-2). n = 4 for each group, from 4 independent experiments. (h) Western blot evaluating levels of hypusinated eIF5a (upper), eIF5a in lysates from Th9-polarized WT and Itk-deficient CD4^+^ T cells, in presence or absence of IL-2. ß-actin was used as a loading control. Relative intensity was calculated by dividing hypusine intensity to eIF5a intensity and by normalizing intensity to WT condition. Data in (h) is from a single experiment (n = 1) representative of multiple experiment analyzed by flow cytometry. Statistical comparisons were made using ratio paired T tests. \**P* < 0.05, \*\**P* < 0.01, \*\*\**P* < 0.001, \*\*\*\**P* < 0.0001.

Protein synthesis is a highly energy-demanding cellular process that is rapidly affected by changes in ATP availability. We therefore used SCENITH (Single-Cell ENergetIc metabolism by profiling Translation inHibition), a flow cytometry-based approach that assesses the relative contribution of different energy-producing pathways to sustain protein synthesis at the single-cell level ^53^. Inclusion of 2-deoxyGlucose (2-DG), an inhibitor of glycolysis, and/or Oligomycin (O), an inhibitor of mitochondrial ATP synthesis allows one to evaluate the dependence of protein synthesis on glycolysis and oxidative phosphorylation, respectively. Naïve T cells when activated undergo a shift from primarily oxidative to glycolytic metabolism ^12^. Accordingly, WT Th9 cells showed a strong decrease in puromycin incorporation in response to 2-DG, but little change in the presence of Oligomycin (Figure 4b). Inclusion of both 2-DG and Oligomycin (DGO), reduced puromycin incorporation even further, supporting a picture of aerobic glycolysis in Th9 cells. Itk-deficient Th9 cells showed decreased puromycin incorporation compared to WT cells, which was further reduced upon inclusion of 2DG. However, inclusion of Oligomycin alone led to an even larger reduction of puromycin incorporation than 2-DG in Itk-deficient Th9 cells (Figure 4b). Thus, Itk-deficient Th9 cells displayed both reduced protein synthesis, and a profound alteration in their metabolic profile, with a strong dependence on mitochondrial oxidative phosphorylation (Figure 4c) and reduced glycolytic capacity (Figure 4d), similar to naïve T cells (Supplementary Figure 6b and c).

Inclusion of IL-2 in the media, however, completely reversed these phenotypes in Itk-deficient cells, both increasing puromycin incorporation (Figure 4a and b) and reversing the dependence on oxidative phosphorylation versus glycolysis (Figure 4b-d). These results support a central role for IL-2 in reprogramming the type of metabolism carried out by activated T cells.

The reduction in protein synthesis and increased dependence on oxidative phosphorylation prompted us to further evaluate mitochondria dynamics. Using Mitotracker red to measure mitochondrial membrane potential, and Mitotracker green to measure mitochondrial mass, revealed a reduction in functional mitochondria (Mitotracker red^hi^ Mitotracker green^hi^) with increased dysfunctional mitochondria (Mitotracker red^lo^ Mitotracker green^hi^) in Itk-deficient Th9 cells, which were normalized by inclusion of IL-2 (Figure 4e-g). Hypusination of the eukaryotic translation factor 5a (EIF5a) is important for translation of mitochondrial proteins ^54^, and requires spermidine, a product of the polyamine biosynthesis pathway ^55^, which was compromised in Itk-deficient cells (Figure 3f). Accordingly, Itk-deficient Th9 cells showed reductions in both total and hypusinated EIF5a compared to WT (Figure 4h). Thus, CD4 T cells require Itk to adapt to the metabolic demands of effector cells.

### Retroviral rescue of defects by c-Myc and caSTAT5

To further evaluate the effects of IL-2 on Itk-deficient Th9 cells, we tested rescuing their defects by introduction of downstream signaling effectors. STAT5 and Myc are transcription factors that play major roles in regulating metabolism downstream of IL-2 ^11, 16, 23,^. Naïve CD4 T cells from WT or Itk-deficient mice were activated and transduced with retroviral constructs expressing either c-Myc or a constitutively-active mutant of STAT5 (caSTAT5), then differentiated under Th9 conditions. To evaluate rescue, we examined expression of the nutrient transporters CD98 and CD71, metabolic capacity as evaluated by SCENITH and IL-9 production. In some conditions, we also added a small amount of IL-2 to the cultures (1-3 units/ml) to support transduction.

Expression of c-Myc significantly increased expression of CD98 and CD71 in Itk-deficient cells (Figure 5a and b). caSTAT5 also improved expression of these transporters although not to the same extent as c-Myc. Indeed, Myc expression was only partially increased by expression of caSTAT5 (Supplementary Figure 6e). Inclusion of 1-3 units/ml IL-2, which did not affect transduction and were not sufficient to maintain rescue at 72h (Supplmentary Figure 1e), significantly improved the rescue in multiple readouts by both STAT5 and c-Myc (Figure 5a-b). Moreover, expression of either c-Myc or caSTAT5 was able to improve protein production as evaluated by puromycin incorporation, and normalize metabolic patterns by increasing dependency on glycolysis and decreasing dependence on oxidative phosphorylation in Itk-deficient Th9 cells (Supplementary Figure 6f). In contrast, neither expression of a constitutively-active Rheb construct (which should activate mTORC1, (Supplementary Figure 6g) nor IRF4 ^36^ improved expression of *Il9* or other readouts in Itk-deficient Th9 cells. Thus, activation of either STAT5 and c-Myc pathways are critical for metabolic reprogramming of Itk-deficient Th9 cells. STAT5 has been shown to bind directly to the *Il9* promoter and is required as a pioneering factor for *Il9* expression; we have previously shown a lack of STAT5 binding to the *Il9* promoter in Itk-deficient Th9 cells ^36^. Notably, while expression of IL-9 was improved by expression of caSTAT5, c-Myc was unable to rescue IL-9 expression (Figure 5c). Thus, metabolic rescue was uncoupled from the expression of IL-9, which required STAT5 activation. Together, these findings support critical but distinct roles for IL-2/STAT5 in the regulation of metabolism and expression of *Il9*.

**Figure 5:**
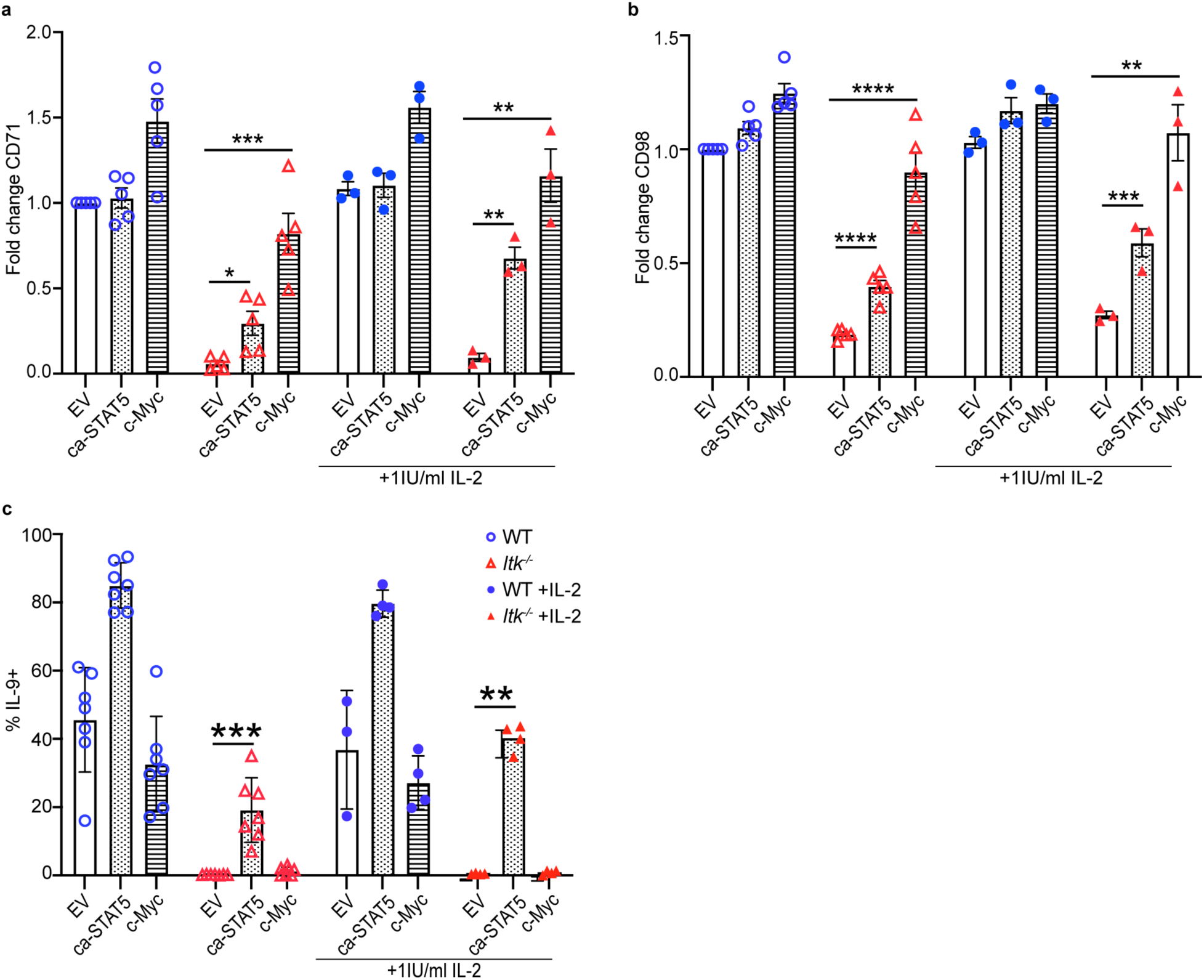
Rescue of defects in Itk-deficient Th9 cells by ca-STAT5 and c-Myc. Naïve CD4^+^ T cells from WT and Itk-deficient mice were differentiated under Th9 conditions. 18 h after activation the cells were transduced with retrovirus containing an empty vector (EV), constitutively active STAT5 (ca-STAT5), or c-Myc in the absence or presence of 1 unit of IL-2. Cells were analyzed at the end of 72 h. (a-c) Histograms summarizing flow cytometry showing fold change of CD71, CD98 and % IL-9+ in Th9-polarized live CD4^+^ T cells. Fold change was calculated by normalizing MFIs to WT EV condition. Blue open circle: WT Th9 cells; Red open triangle: Itk-deficient Th9 cells; Blue filled circle: WT+IL-2 Th9 cells; Red filled triangle: Itk-deficient + IL-2 Th9 cells. n = 3 - 7 for each group, from 3 - 7 independent experiments. Statistical comparisons were made using normal unpaired T tests. \**P* < 0.05, \*\**P* < 0.01, \*\*\**P* < 0.001, \*\*\*\**P* < 0.0001.

### ATAC-seq reveals strong defects in AP-1-mediated chromatin accessibility

When evaluating rescue, we noted that inclusion of small amounts of IL-2, which did not affect transduction and were not sufficient to maintain rescue at 72h, significantly improved the rescue in multiple readouts by both STAT5 and Myc. While a number of factors could contribute to these observations, it suggested that IL-2 may have additional effects beyond those mediated by STAT5 and Myc. To further characterize defects in Itk-deficient cells and their rescue by IL-2, we evaluated their chromatin landscape by ATAC-Seq (Supplemental Table 2). As expected, we observed STAT5 binding sites within differentially accessible regions (DARs) of chromatin between WT and Itk-deficient Th9 cells (Figure 6a), as well as among the DARs between Itk-deficient Th9 cells cultured in the presence or absence of IL-2 (Figure 6b). However, by far the most significant differentially accessible regions were those containing binding sites for AP-1 family members, including Jun and Fos family members, and BATF, an unconventional AP-1 family member that is important for *Il9* expression (Figure 6a-e). Of note, evaluation of DEGs increased in WT compared to Itk-deficient Th9 cells predicted that AP-1 family members were among the top transcription factors associated with expression of these genes (Supplementary Figure 7a).

**Figure 6:**
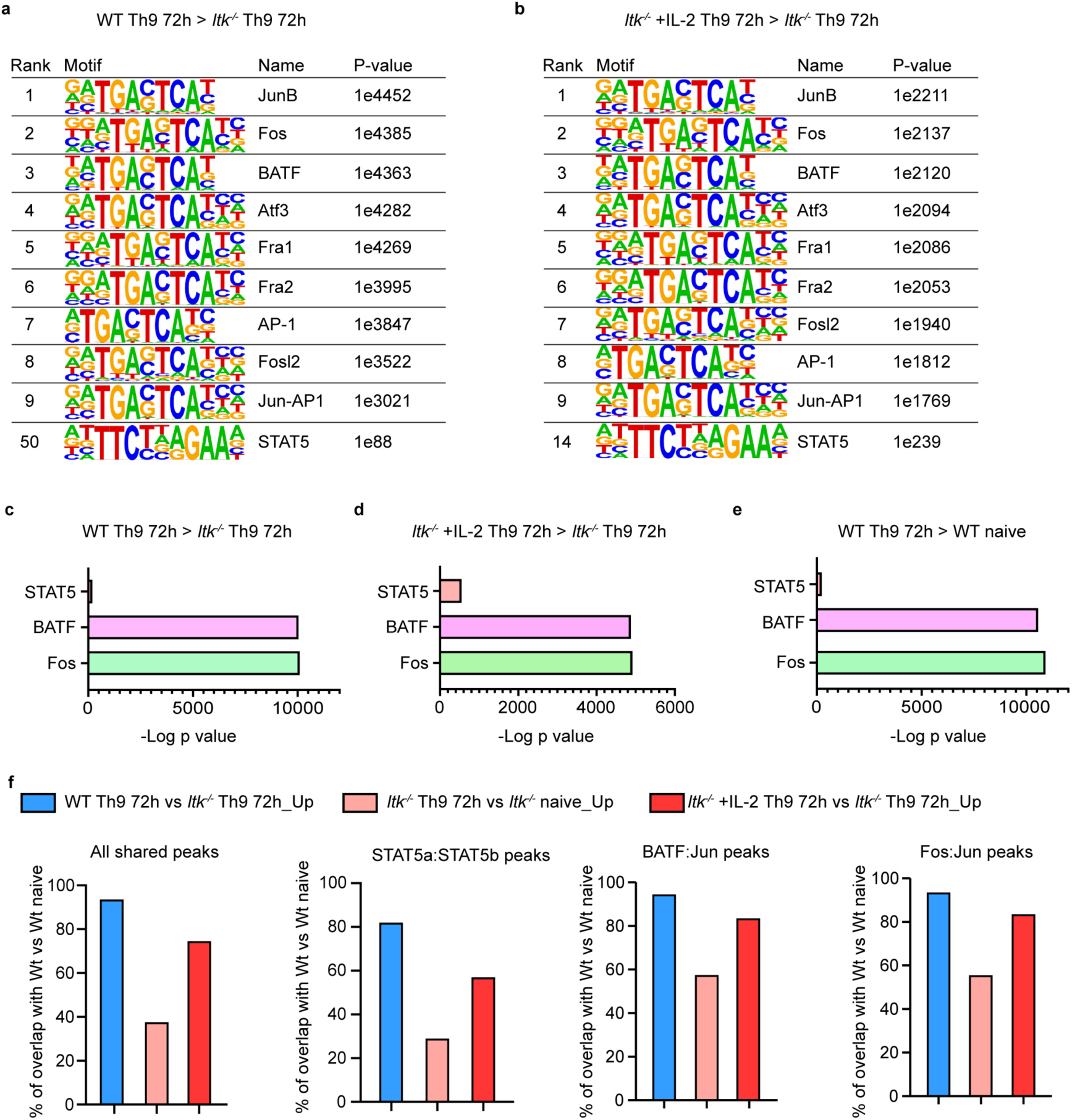
Top differentially accessible chromatin peaks affected by Itk and by IL-2 are defined by AP-1-binding motifs. (a-b) Top DNA-binding motifs and STAT5-binding motif enrichment in differentially accessible chromatin as determined by ATAC-seq. Known transcription factor binding motifs in differentially accessible regions (DAR) were identified by known HOMER analysis, adjusted P values shown. (a) WT 72 h versus Itk-deficient 72 h Th9 cell. (b) Itk-deficient Th9 cells plus IL-2 versus Itk-deficient Th9 cells 72h. (c-e) Histograms showing the adjusted P values of the top 3 motifs along with the STAT5 motif from HOMER analysis in each of the 3 conditions; (Left: WT 72 h versus Itk-deficient Th9 cells 72 h, Middle: Itk-deficient Th9 cells +IL-2 versus Itk-deficient 72 h Th9 cells 72 h, or Right: WT 72 h Th9 cells versus WT naïve) plotted using -log p value. In all the conditions, the top 3 overrepresented motifs belong to the AP-1 transcription factor family. (f) Histograms depicting the % of overlap of indicated peaks (All, STAT5a:STAT5b, BATF:Jun, and Fos:Jun peaks) that are higher in WT versus Itk-deficient Th9 cells at 72 h (left); Itk-deficient Th9 72 h versus Itk-deficient naive (middle); or Itk-deficient+IL-2 Th9 72 h versus Itk-deficient Th9 72 h (right) compared with DARs from WT 72 h Th9 cells versus WT naïve.

Evaluation of chromatin in WT cells stimulated by the TCR and CD28 has shown that AP-1 plays a critical role in the major reorganization of chromatin seen in response to TCR plus CD28; AP-1 motifs, including binding sites for Jun, Fos and BATF family members, are the strongest changes in accessible regions of chromatin first seen in response to TCR signaling in human CD4 T cells^43^. Differential expression of AP-1 targets are also among the earliest defects seen upon TCR stimulation of Itk-deficient CD8 cells ^56^. Similarly, the most significant DARs in WT Th9 cells compared to WT naïve cells, were AP-1 binding sites (Supplementary Figure 7b and Figure 6e). In contrast, the top DARs in Itk-deficient Th9 cells compared to Itk-deficient naïve cells did not show AP-1 signatures (Supplementary Figure 7c and d), highlighting the role of Itk in promoting AP-1-mediated chromatin reorganization upon TCR activation. Remarkably, the DARs in IL2-rescued Itk-deficient cells compared to Itk-deficient cells also had similar strong signatures for AP-1 family members (Figure 6b and d). Evaluation of all DARs between WT vs Itk-deficient Th9 cells showed a high percentage of overlap between DARs associated with T cell activation (WT Th9 vs WT naive cells) (Figure 6f, left panel). The percentage of overlap of DARs between Itk-deficient Th9 cells vs Itk naïve cells with DARs associated with T cell activation was much lower, but was improved by IL-2. Similar findings were seen with STAT5 binding sites, as expected (Figure 6f, second panel), but also with multiple AP-1 family members (Figure 6f, right panels).

Although less appreciated than STAT5, IL-2 also activates Ras-MAPK pathways through the binding of SHC to the IL2Rβ chain and recruitment of GRB2 and SOS, a major guanine nucleotide exchange factor for Ras, which lies upstream of MAPK/ERK and AP-1^11^. Our observations suggest that IL-2 rescues T cells receiving weak TCR and costimulatory signals in part by activating MAPK-AP-1 pathways. Indeed, Itk-deficient Th9 cells show impaired TCR-induced pERK as determined by flow cytometric analyses (Figure 7a), consistent with their defects in activating PLCγ1. However, inclusion of IL-2 sustained ERK activation upon TCR engagement of both WT and Itk-deficient Th9 cells (Figure 7b), most notably at 5 min post-stimulation.

**Figure 7:**
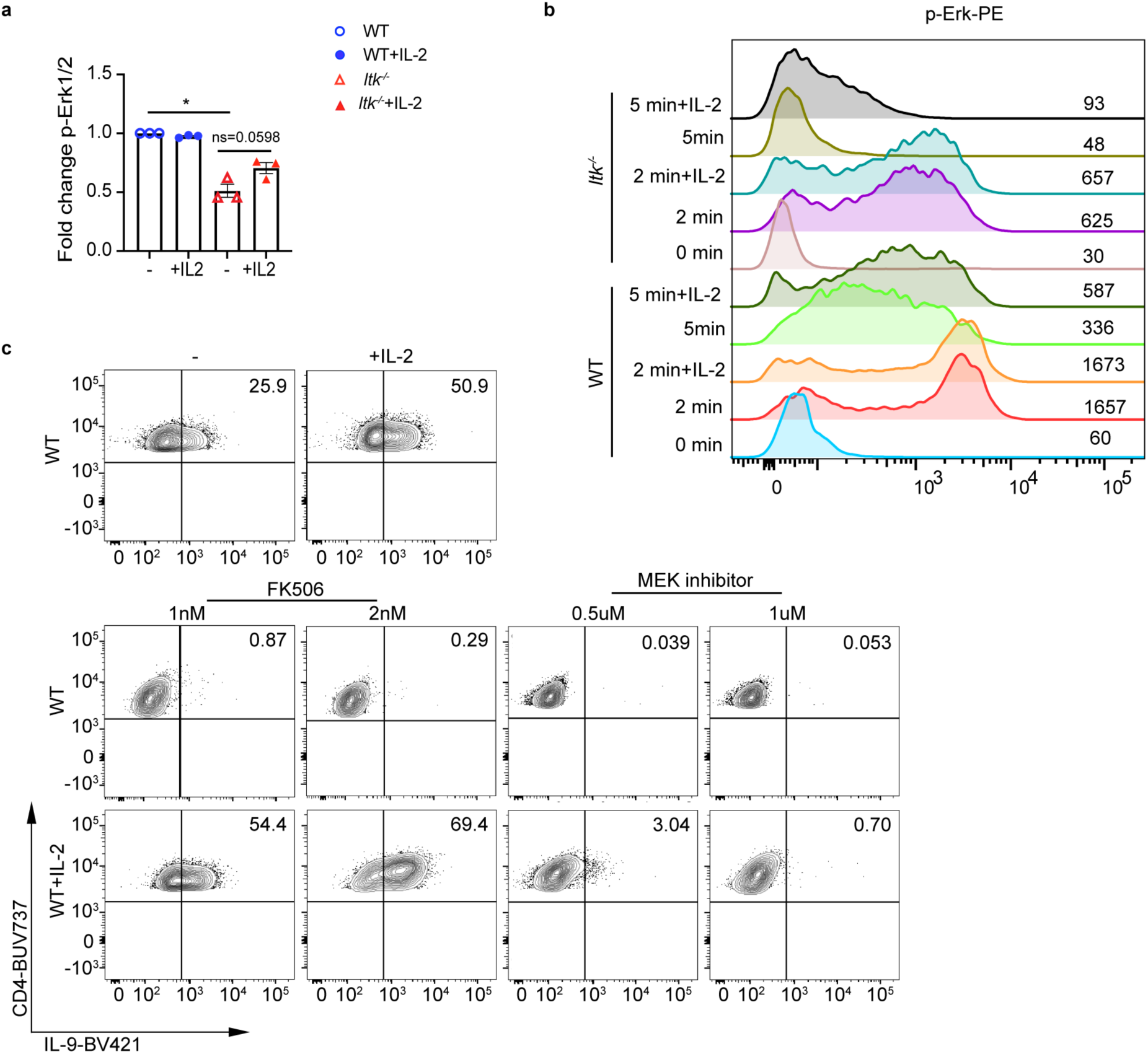
MEK inhibition but not NFAT inhibition prevents IL-2-mediated rescue of Itk-deficient cells. Naïve CD4^+^ T cells from WT and Itk-deficient mice were polarized under Th9 conditions (+/- IL-2) for 72 h. (a) Summary of fold change of p-Erk1/2 in Th9-polarized live CD4^+^ T cells, normalized to WT Th9 cells. Blue: WT Th9 cells; Red: Itk-deficient Th9 cells. n = 3 for each group, from 3 independent experiments. (b) Naïve CD4^+^ T cells from WT and Itk-deficient mice were polarized under Th9 conditions for 48 h and TCR crosslinking was performed (+/- IL-2). Representative flow cytometry plots of p-Erk crosslinking assay. (c) Representative flow cytometry plots showing IL-9 production in Th9-polarized live WT CD4^+^ T cells (-/+ IL-2) in presence or absence of FK506 and MEK inhibitor (PD 0325901). Statistical comparisons (a) were made using normal unpaired T tests. \**P* < 0.05.

AP-1 and NFAT are critical for *Il2* expression; inhibition of NFAT using FK506, or inhibition of MEK, an upstream activator of ERK pathways that are required for the induction of ELK1 and Fos family members, prevented expression of IL-9 (Figure 7c, middle panels). Inclusion of IL-2 rescued the expression of IL-9 in FK506-treated cells, even to levels above that seen in the absence of FK506, consistent with the major effect of FK506 being upstream of IL-2. However, IL-2 was not able to improve expression of IL-9 in MEK-inhibited cells (Figure 7c, right lower panels). Furthermore, inhibition of MEK also prevented effective IL-2-mediated rescue of Myc and nutrient transporters, suggesting that MEK-mediated pathways are critical for IL-2-mediated effects (Supplementary Figure 7e).

Together, these results suggest that IL-2 plays a critical role in rescuing activation of Th9 cells, likely through both the activation of STAT5 and expression of Myc, as well as by rescuing AP-1-mediated chromatin changes. Our results therefore also suggest a major role for activation of AP-1 in the ability of IL-2 to rescue weakly activated T cells in the absence of Itk.

## Discussion

Using Itk-deficient CD4^+^ Th9 cells as a model system, we show that Itk is required for the metabolic reprogramming associated with effector T cell activation and that this is regulated in large part by IL-2. We further provide evidence that IL-2 plays a role in rescuing AP-1-mediated chromatin changes associated with activation of T cells through the TCR plus CD28. Our data highlight the key role that Itk plays in promoting anabolic metabolism, but also provide new insight into signal integration in T cell activation, particularly under conditions of weak TCR stimulation.

Th9 cells are increasingly recognized in multiple inflammatory situations where IL-9 expression and effector function have been shown in the context of asthma, autoimmunity and cancer ^40, 57^. The differentiation conditions for Th9 cells in culture, which include TGFβ, a known suppressor of TCR signaling ^58^, result in fairly weak T cell stimulation with low IL-2 production. Nonetheless, expression of IL-9 has an absolute requirement for IL-2, with STAT5 binding to sites in the Il9 promoter ^41^ and acting as a pioneering factor required for accessibility for binding of BATF, an AP-1 family member and IRF4^41, 45, 59^.

Itk is a major component of TCR signaling that is required for the full phosphorylation of PLC-γ1, and the downstream activation of NFAT, AP-1 and NF-κB transcription factors required for expression of *Il2* and other features of T cell activation ^26, 27, 32, 56^, as well as the induction of mTORC1 and Myc ^30^. The importance of Itk in T cell activation is underscored by recent data demonstrating a major role for SLP-76-Itk mediated signaling in promoting CAR-T cell function, including induction of IL-2 ^60^. Indeed, expression of IL-2 is markedly impaired in Itk-deficient cells, including Th9 cells ^4, 28, 36, 61, 62^. Whether defects in Th9 cells contribute to phenotypes associated with Itk-deficiency, which include impaired response to models of asthma, Type 2 parasitic infections and autoimmunity^36, 37, 63^ is less clear; these have been largely attributed to impaired Th2 or Th17 responses seen in CD4^+^ T cells from mice that are Itk-deficient or treated with Itk inhibitors ^30, 32, 37^.

IL-2 has previously been shown to help maintain weakly-stimulated T cells ^6, 22, 64, 65^; data from mixed cultures using two different MHC Class I-restricted TCR transgenic cells have demonstrated that agonist-activated cells rescued proliferation of partial-agonist-activated cells via production of IL-2 ^6^. Similarly, differentiation of Itk-deficient cells under Th9 conditions is also rescued by co-culture with WT cells ^36^. While study of partial agonists highlighted a role for PI3K activation in IL-2-mediated rescue of proliferation of weakly activated cells ^6^, we note that PI3K can also promote activation of RAS-MAPK, mTORC1 and Myc-associated pathways in T cells ^66^. Our work extend studies of Cantrell ^11, 16^, Villarino and O’Shea ^23^, and Zamoyska and colleagues ^22^ which underscored roles of IL-2, STAT5 and Myc in regulating T cell metabolism, nutrient transport and protein synthesis; these pathways are all defective in the absence of Itk, suggesting that Itk is a critical signaling node promoting T cell metabolic changes via IL-2. Many of these effects are most pronounced several days post-stimulation ^22^, as are those from IL-2 “stealing” by Tregs ^8^, similar to the timing we see for defects in Itk-deficient cells. Our work further highlights the role of IL-2 in changing the type of metabolism to a more glycolytic-dependent and synthetic machinery. This is likely to result from increased expression of glycolytic enzymes and nutrient transporters, which increase availability of glucose, but also amino acids, and lipids from the environment. In turn, these nutrient building blocks are used to support the increased energy demands required for cell growth and division, key features of T cell activation. Together these studies provide a picture of IL-2 as a critical gatekeeper for promoting and maintaining anabolic metabolism and protein synthesis. It is of note that Th9 cells are particularly dependent on both IL-2, glucose and glycolysis ^67,68^.

However, although multiple studies highlight the roles of STAT5 and Myc downstream of IL-2, our chromatin analyses reveal that AP-1 is also an important component by which IL-2 contributes to T cell activation. Although IL-2 rescued STAT5-associated markings in Itk-deficient Th9 cells in the presence of IL-2, these defects were less significant than changes associated with AP-1-binding sites. Indeed, IL-2 sustained activation of ERK in both WT and Itk-deficient cells. Moreover, our observation that MEK was critical for IL-2-mediated rescue of Itk-deficient T cells, suggests direct effects on signaling pathways activated by the TCR. Of note, the acquisition of AP-1-associated chromatin modifications by TCR activation requires CD28 costimulation ^43^. While these effects may result from direct effects of CD28 on AP-1, CD28 is also a strong activator of *Il2* expression. It is also of interest that the AP-l family members, FosL2 and BATF, have been implicated in regulating metabolic changes required for CD8 T cell activation ^69,70^. Moreover, changes in metabolism may also help promote changes in chromatin ^21^. Thus, our work reveals that multiple IL-2-mediated signaling pathways converge to support T cell activation.

Our studies therefore uncover new features of the role of Itk in T-cell function, but also provide insight into mechanisms by which IL-2 complements impaired T-cell activation, both by supporting metabolic changes required for the expansion and maintenance of protein synthesis machinery, and by enhancing AP-1-induced chromatin changes associated with activated T cells. With the development of inhibitors of Ras/Raf pathways for cancer treatment, our findings have implications for potential consequences for T cell function. We have focused on Th9 cells, whether the same effects are seen under other conditions of T cell stimulation remains an important question. IL-2 has been found to overcome repressive effects of the tumor environment on T cells ^71^. Intriguingly, a recent CRISPR screen has shown that these repressive conditions can also be overcome by activation of Ras via targeting of the Ras-GAP, RASA2 ^72^. Together, these data suggest our findings have broader implications for understanding the multifaceted aspects of IL-2 signaling and the intersection of signaling pathways emanating from TCR, costimulation, cytokines and nutrients that promote T cell functional responses.

## RESOURCE AVAILABILITY

### Lead contact

Requests for further information, resources, and reagents should be directed to, and will be fulfilled by, the lead contact, Pamela Schwartzberg.

### Materials availability

This study did not generate new unique reagents.

### Data and code availability

RNA-seq and ATAC-seq data have been deposited in the Gene Expression Omnibus (GEO) Accession numbers GSE355239 for RNA-seq and GSE355204 for ATAC-seq and will be available upon publication. Accession numbers are also listed in the key resources table. This paper does not report original code. Any additional information required to reanalyze the data reported in this paper is available from the lead contact upon request.

## ACKNOWLEDGMENTS

This research was supported by the Intramural Research Program of the National Institutes of Health (NIH). The contributions of the NIH authors are considered Works of the United States Government. The findings and conclusions presented in this paper are those of the authors and do not necessarily reflect the views of the NIH or the U.S. Department of Health and Human Services. The authors would like to thank JL Cannons and other members of the Schwartzberg lab for helpful suggestions, edits and input, SM Anderson and MA Kirby for cell sorting and Selamawit Belda and the animal care staff of NIAID and NHGRI.

## AUTHOR CONTRIBUTIONS

Z.K., J.G.R. and P.L.S, conceived and designed the study. Z.K., D.P.G., X.Z., and A.D., performed experiments. Z.K., D.P.G., X.Z., A.D., T.M., and Y.Z. analyzed data. J.M.R., and H.S., provided technical expertise. R.A., N.T., J.Z., and P.L.S. provided critical scientific input and/or reagents. Z.K., and P.L.S. prepared the manuscript. All authors contributed to the final review and editing of the paper.

## SUPPLEMENTAL INFORMATION

Supplemental information can be found online at…..

## Star * Methods

**KEY RESOURCES TABLE: submitted as a separate file**

### EXPERIMENTAL MODEL

#### Mice

*Itk ^−/-^* mice ^4^ were backcrossed > 12 times to C57BL6/J. *Itk^fl/fl^* (CKO) mice generated on a C57Bl6/J background have been previously described ^45^ and were crossed to CD2 Cre mice (Jax Strain: 027406) ^73^. Mouse genotypes from tail biopsies were determined using real time PCR using specific probes (Transnetyx, Cordova, TN). C57Bl6/J mice (Jax strain: 664) were used as controls. For all experiments, age and sex matched mice between 8-12 weeks of age were used. Mice were maintained and treated under specific pathogen free (SPF) conditions in accordance with the approved protocols of Animal Care and Use committees of NIAID (protocols LISB-22E and LISB-8E) and NHGRI (G98-3) at the NIH (Animal Welfare Assurance #A-4149-01).

#### Mouse T cell culture

Naïve T cells (1.1-1.5 ×10^5^) and T-depleted APCs (1×10^6^) were mixed at 1:9 ratio and were plated into wells of a 48-well plate in 1mL of complete IMDM media (10% FBS, 100 U/mL Penicillin/Streptomycin, 2mM L-Glutamine and 0.05mM 2-β-mercaptoethanol) and activated with anti-CD3ε (1μg/mL), and anti-CD28 (3μg/mL), in the presence of cytokines and blocking antibodies under Th9 conditions (30 ng/mL IL-4, 7.5 ng/mL TGF β 1, 15 ng/mL mTL1A along with 15 μg/mL anti-IFN-g and 15 μg/mL anti-IL-12 for 3 days or as indicated in figure legends. For evaluating responses to IL-2, sorted naïve CD4^+^ T cells were stimulated under Th9 conditions, in the absence or presence of hIL-2 (100 IU/ml) or as indicated in figure legends.

#### Papain-challenge

WT and *Itk^−/-^* mice were anesthetized with isoflurane and exposed intranasally (IN) to 40 μg papain in 20 μl PBS on day 0, 1, 2, and rechallenged on day 13, 14 and 15 ^74^. Control mice were challenged with 20 μl PBS.

### METHOD DETAILS

#### Mouse T-cell purification

Naïve CD4 T cells were isolated from spleen and lymph nodes using Miltenyi mouse naïve CD4 T cell isolation kits. Mitomycin C treated T-depleted splenocytes from C57Bl6/J mice were used as antigen presenting cells (APCs). APCs were prepared by depleting T cells from splenocyte suspensions by labeling with CD4-FITC (1/200) and CD8a-FITC (1/200) and negatively selecting labelled cells using anti-FITC Microbeads (Miltenyi), then treating with 50 μg/mL Mitomycin C for 40 min at 37 °C, followed by washing 3x with 1x PBS.

#### Antibodies, inhibitors and flow cytometry

All flow cytometry antibodies were purchased from BD, Biolegend, Abcam, Thermo Fisher or Cell Signaling Technologies (Key Resources Table). Inhibitors for inhibitor studies were purchased from Millipore Sigma (Key Resources Table). Surface antibody staining was performed in FACS buffer (1X PBS supplemented with 2% FBS and 1mM EDTA) for 30 minutes at 4°C. For transcription factor staining, cells were fixed and permeabilized using the Foxp3 staining kit (fixation for 20-25 minutes at 4°C, followed by intracellular staining for a minimum of 1 hour at 4°C). For intracellular cytokine analysis, cells were restimulated with PMA (50ng/mL) and Ionomycin (500ng/mL) in the presence of GolgiStop (1/2000) at 37°C for 4 hours. Cytokine staining was performed using BD Cytofix Fixation/Permeabilization Kit (fixation for 20-25 minutes at 4°C followed by intracellular staining for a minimum of 1 hour at 4°C). Staining of phospho-proteins was performed using fixation in 4% PFA (20-25 minutes at 4°C) followed by permeabilization using ice-cold 100% methanol (1 hour at -20°C) and intracellular staining in (0.5% Triton X-100, 0.1% BSA in PBS, a minimum of 1 hour but preferably overnight at 4°C) in 50μL volume. Cells were acquired using a Fortessa (BD) flow cytometer and analyzed using FlowJo software (v10.10.0).

#### 2-NBDG uptake

After 3 days of differentiation Th9 cells were treated in complete glucose-free RPMI medium (with 10% FBS, 100 U/mL Penicillin/Streptomycin, 2mM L-Glutamine and 0.05mM 2-β-mercaptoethanol) for 1hr. 2-NBDG (1/200) was added, and cells were incubated for 10 min in the incubator at 37°C. After treatment, cells were spun down and cell culture supernatant was removed. Cells were washed 2X with FACS buffer. Cells were then stained with surface markers for 30 minutes at 4°C, washed 2X with FACS buffer and analyzed immediately on the cytometer.

#### BODIPY uptake

To measure fatty acid uptake ^75^, 3 days differentiated Th9 cells were resuspended in HBSS containing BODIPY FL C12 at a final concentration of 0.5μM and incubated in the dark for 30min at 37°C. Cells were then washed 2X with FACS buffer to remove staining solution, followed by surface staining for 30 minutes at 4°C and then washed 2X with FACS buffer and analyzed immediately on the cytometer.

#### Autophagy staining

1* 10^5^ – 5*10^5^ cells were washed and resuspended in 100ul of HBSS containing 5% FBS. 100ul of diluted green stain solution (1/1000 in HBSS containing 5% FBS) was added to each sample and incubated for 30 minutes at room temperature (RT) or 37°C in the dark. After treatment, cells were collected by centrifugation and washed 2X with FACS buffer. Cells were then stained with surface markers for 30 minutes at 4°C, washed 2X with FACS buffer and analyzed immediately on the cytometer.

#### Mitochondrial staining

Cells were stained with surface markers for 15-20 minutes at RT, washed 2X with pre-warmed HBSS buffer and centrifuged to remove the supernatant. Cells were then resuspended in pre-warmed staining solution [1x HBSS containing 100nM Mitotracker green FM and 100nM mitotracker red CMXRos] and incubated for 30 minutes at 37°C. After staining cells were washed 2X in pre-warmed HBSS buffer and analyzed immediately on the cytometer.

#### Bulk RNAseq libraries and analyses

Live naïve CD4 T cells (CD4^+^CD8α^−^TCRβ^+^CD25^−^CD44^−^CD62L^+^) were sorted from spleens and lymph nodes and were resuspended in 1mL of Trizol (n=3 for each group). Th9 polarized cells (-/+ hIL-2) were generated *in vitro* from naïve CD4^+^ T cells (as described) and live CD4^+^ cells were sorted directly into Trizol (1mL final volume). Total RNA was isolated from samples. RNA was quantified using Qubit RNA high sensitivity reagents and 20ng of total RNA was used as input for RNAseq library preparation. Libraries were prepared using the NEBNext poly(A)+ mRNA magnetic isolation module and NEBNext Ultra RNA Library prep kit. Libraries were sequenced using the NovaSeq 6000 platform (Illumina) and underwent paired-end sequencing to produce between 59 to 129 million pass filter reads with more than 93% of bases above the quality score of Q30. RNA-seq was done in three biological replicates per genotype.

RNA-seq data was processed using the RNA-seek workflow v1.9.5 (https://doi.org/10.5281/zenodo.5223025) with the computational resources of the NIH HPC Biowulf cluster. (http://hpc.nih.gov). In brief, reads were trimmed using cutadapt v1.18 ^76^ and aligned to the mm10 reference genome and Gencode release M21 using STAR v2.7.6a ^77^ in 2-pass basic mode. Expression levels were quantified with RSEM v1.3.0 ^78^. Differential analysis was completed with limma 3.52.4 ^79^ with the following pre-filtering parameters: minimum CPM of 1 in 2 libraries. Genes were considered significant if they had an FDR less than 0.1 and an absolute fold change greater than 1.5. Venn diagrams were created using ggvenn 0.1.19. For GO biological processes analyses, ClusterProfiler 4.4.4 ^80, 81^ and GO.db 3.15.0 were utilized. Related significant GO pathways ^50^ were collapsed using the simplify function. For Figure 3A, KEGG pathway enrichment was calculated using ClusterProfiler 4.20.0 and KEGGREST 1.52.2. For Figure 4D, ClusterProfiler 4.8.2 and KEGGREST 1.40.0 were used. All figures were created to match the style of enrichplot 1.16.2. Heatmaps of the FPKM-normalized data was created with ComplexHeatmap 2.28.0 ^82, 83^.

Gene set enrichment analysis (GSEA) was performed as described ^50^. We utilized the Chip platform Mouse_Ensembl_ID_MSigDB.v2022.1 to compare the differentially expressed genes between WT and *Itk ^−/-^* CD4 T cells.

ChEA3 transcription factor enrichment analyses were performed as described ^84^. We utilized the ENCODE CHIP-Seq platform as our library to predict transcription factors (TFs) associated with our input sets of genes, which included differentially expressed genes between WT and *Itk ^−/-^* CD4 T cells at 72h that had a log_2_foldchange of ≥1.5.

#### Puromycin incorporation and SCENITH

For puromycin incorporation alone, cells were treated with OPP (20μM) and stained using previously published protocol ^85^. In short, cells were stained with OPP and washed once with ice cold FACS buffer, followed by surface staining. After surface staining, cells were washed with FACS buffer and fixed with 1%PFA for 15min at 4°C. Cells were subsequently permeabilized using 1x Saponin permeabilization buffer (0.1% (wt/vol) Saponin + 3% FBS in 1x PBS) followed by staining with click-it reagent.

SCENITH was performed using the SCENITH™ kit (available from GammaOmics SAS). After 3 days of differentiation or unless otherwise mentioned in figure legends, cells were washed and 0.1*10^6^ cells/well were transferred to 96 well plates. Cells were incubated with metabolic inhibitors and puromycin as described previously ^53^. Alternatively, some experiments were also performed using O-propargylpuromycin (OPP) reagent following previously published protocol ^85^. Samples were analyzed by flow cytometry. Mitochondrial dependence and glycolytic capacity were calculated as described previously ^53^. Mitochondrial dependence was calculated using MFI of puromycin in the different treatments: [100*{(MFI of Control-MFI of Oligomycin)/(MFI of Control-MFI of Deoxyglucose+Oligomycin)}] and glycolytic capacity was measured as [100-Mitochondrial dependence].

#### Papain-challenge tissue harvest

24hours after the last challenge, mice were euthanized and mice heart were perfused with PBS. To prepare single-cell suspensions for flow cytometry, lung tissue was cut into small pieces and digested in 0.25 mg/ml of Liberase DL for 20 min at 37°C followed by rigorous vortexing. The samples were incubated again for 20 min at 37°C followed by rigorous vortexing. Tissue was subsequently processed through a 70-μm filter and treated with ACK lysis buffer to remove red blood cells. Single-cell suspensions were reconstituted in complete media, counted, stained and used for flow cytometry analysis.

#### CTV proliferation assay and cell size

Equivalent number of naïve CD4 T cells (1*10^6^ - 3*10^6^) from WT and *Itk ^−/-^* mice were stained with Cell Trace Violet (CTV) (1/1000) vortexed, mixed thoroughly and incubated at 37°C for 15 minutes. After the stipulated time, 100% FBS was added (1:1) to the stained cells and incubated for 5 minutes at 37°C. The cells were then washed 3X with complete media, counted and put into culture for differentiation (as described) to follow proliferation kinetics. Proliferation index was calculated using FlowJo’s proliferation modeling tool.

Cell volume was calculated by measuring the diameter of a cell using the Vi-Cell Blu (Beckman Coulter) counter.

#### Cell cycle assay

After 3 days of differentiation or unless otherwise mentioned in figure legends, cells were incubated with 10 μM EdU for 2 hours at 37°C followed by staining using manufacturer’s protocol. EdU labelled fixed cells were stained with FxCycle Violet stain (1/1000) for 30 minutes at RT followed by analyzing on the flow cytometer.

#### Western blot analysis

Th9 polarized cells (-/+ hIL-2) were generated *in vitro* (as described) and live 1*10^6^ - 2*10^6^ CD4^+^ T cells were sorted into complete IMDM media for WB analysis. After sorting, cells were washed in ice-cold PBS and lysed in lysis buffer [0.5% Triton X-100, 10 mM Tris-pH 7.4, 150 mM NaCl, 2 mM Na_3_VO_4_, 10 mM NaF, 1 mM EDTA and protease inhibitor]. After lysis lysates were spun down and supernatants boiled in sample buffer. Proteins were separated by SDS-PAGE and transferred onto PVDF membrane. Membranes underwent blocking (TBS plus 5% BSA, 0.1% Tween-20) and were incubated with primary antibodies overnight (4°C).

Subsequently, membranes were incubated with HRP-conjugated secondary antibodies for 60 min (room temperature). Immunoblotting was performed using hypusine specific antibody against EIF5A, or antibodies against total EIF5A, and β-Actin. Antibodies were used at 1:1000 dilution. Immunoblots were analyzed with the Bio-rad chemi-doc imaging software.

#### Retroviral transduction

For retrovirus production, 70-80% confluent HEK 293T cells (0.7 * 10^6^ cells plated/well in 6 well plates, 24 hours prior to transfection) were co-transfected with GFP-pMIGR, ca-STAT5 - pMIGR, and pMy-Myc-T2A-mOrange (2μg) along with pCL-Eco helper plasmid (1μg) in pre-warmed opti-MEM using Mirus TransIT-293 as a transfection reagent. Prior to transfection, the media in all wells was replaced with fresh prewarmed DMEM media. The transfection mix was incubated at room temperature for 20mins and then added to the wells dropwise. 48 hours post-transfection, cell supernatants were collected and incubated with 5x PEG-IT reagent (SBI) overnight at 4°C. Precipitated retrovirus was centrifuged at 1500xg for 30 minutes and supernatants were discarded. The retroviral pellet was centrifugated again at 1500xg for 5 minutes, supernatant discarded and concentrated retrovirus was reconstituted in complete IMDM (150μL of media per 3mL of supernatant used). For retroviral transduction, naïve CD4 T cells were activated as described above. 18 hours post activation concentrated retrovirus (20μL) was mixed with polybrene A (8µg/mL final), added to 1mL of Th9 polarized cells in a 48 well plate and spinfected at 2500rpm for 1.5 hour at RT. Transduced cells were subsequently cultured at 37°C for a total of 72 hours, without changing differentiation media. Transduced cells were detected by flow cytometry.

#### ATACseq and analysis

1×10^4^ viable *in vitro* polarized Th9 cells were sorted into 500μL of MACS buffer (1X PBS supplemented with 0.5% BSA and 1mM EDTA) using an Aria Fusion Sorter (BD). Cells were pelleted and resuspended in 50uL of transposase mixture including 25μL 2xTD buffer (Illumina), 2.5μL TDE1 (Illumina), 0.5μL 1% digitonin (Promega) and 22uL water.

Tagmentation was performed by incubation at 37°C for 30 minutes at 300rpm. Following incubation, DNA was purified using a Qiagen MinElute kit, eluting samples in 10uL. Purified tagmented DNA was PCR amplified using previously described primers ^86^, with 12 cycles of amplification. Amplified libraries were purified using a Qiagen PCR cleanup kit and sequenced for 200 cycles (paired-end reads) on a NovaSeq Xplus 1.5B (Illumina). ATAC-seq was done in three biological replicates per genotype.

#### Quality check and mapping to reference—

Paired-end ATAC-seq reads were processed using our in-house chrom-seek workflow v2.2.5 (https://zenodo.org/records/19224111) ^87^ with the mouse mm10 reference genome. In brief, reads were trimmed to remove adapters and low-quality regions with Cutadapt v4.4 ^76^. Trimmed reads were mapped to a composite mm10 depletion index containing mitochondrial, ribosomal DNA, and blacklist v2 sequences with BWA-MEM v0.7.17 ^88^. Unmapped reads were retained with SAMtools v1.17 ^89^ using the -f4 flag and converted back to paired FASTQ format with Picard ^90^ SamToFastq. The retained reads were then aligned to the mm10 reference genome with BWA-MEM and coordinate-sorted with SAMtools. Alignments with a mapping quality (mapQ) score less than 6 were removed. PCR duplicates were removed using Picard MarkDuplicates.

#### Peak calling, annotation, and differential accessibility analysis—

For each prespecified pairwise comparison, peaks were called using Genrich ^91^ v0.6 with parameters -j -y -r -v -d 150 -m 5 -e chrM,chrY. Genrich peak sets were used for downstream differential accessibility analysis using Diffbind v2.15.2 ^92, 93^ and DESeq2 v1.36.0 ^94^ with default parameters. Peaks were also annotated using UROPA v4.0 ^95^ with the mm10 GENCODE vM25 gene annotation. In UROPA analysis, peaks were associated with the nearest transcription start site (TSS) of a protein-coding gene (attribute.value = “protein_coding” and feature.anchor = “start”). Three sequential queries were performed, differing in the maximum allowed distance from the TSS, which was set to 3 kb, 10 kb, and 100 kb, respectively.

#### Transcription factor motif enrichment—

Transcription factor motif enrichment was assessed using HOMER ^96^ findMotifsGenome.pl v4.11.1 and MEME AME v5.5.5 ^97^ on the differential-accessibility results. For each comparison, regions with increased and decreased chromatin accessibility were analyzed separately. For HOMER analysis, findMotifsGenome.pl was executed against the mm10 reference genome using the exact peak size (-size given). Comparisons with less than 20 peaks were skipped.

Known motif enrichment was additionally assessed using MEME AME with the default parameters against JASPAR 2018 ^98^ CORE vertebrate non-redundant motif collection.

#### Overlap of peaks between selected comparisons—

Overlap analyses were performed for selected comparisons using all differentially accessible regions and subsets of regions containing selected AP-1 or STAT5 motifs. AP-1-associated motifs included BATF::JUN, FOSL1::JUNB, FOSL1::JUND, FOS::JUN, JUN::JUNB, and FOSL1::JUN, while STAT5-associated regions were defined using the STAT5a::STAT5b motif. Motif-positive regions were defined as peaks containing motif occurrences classified as true positives in the AME motif calls. Genomic overlaps were identified using findOverlaps function in the R package GenomicRanges v1.64, with regions sharing at least 1 bp considered overlapping and ignoring strand (ignore.strand = TRUE). The number and proportion of overlapping regions were summarized for each comparison and motif-defined subset.

#### TCR stimulation

For signaling studies with mouse CD4 T cells, naïve CD4 T cells were stimulated using APCs with anti-CD3ε (1 μg/ml) and anti-CD28 (3 μg/ml) to Th9 lineage for 48 h at 37°C, as previously described. Following culture, activated CD4 T cells were purified using a Miltenyi mouse CD4 T cell isolation kit. Purified activated CD4 T cells were resuspended in serum-free IMDM and rested at 37°C for 2 h. Cells were subsequently counted and coated with anti-CD3ε (1 μg/ml) in PBS for 15 min at 4°C. Cells were washed with 1X PBS, resuspended in pre-warmed serum-free IMDM alone at 4 × 10^6^ cells/ml, and incubated at 37°C for 10 min. Samples were subsequently stimulated by adding prewarmed anti-Armenian hamster (5 μg/ml final) in the presence or absence of 100IU/ml IL-2 in IMDM to preincubated cells, and cells were fixed at desired time points in PFA (4% final, 20 min at room temperature). Cells were stained following the phospho-staining protocol outlined above.

### QUANTIFICATION AND STATISTICAL ANALYSIS

Data were analyzed using Prism version 10 (GraphPad software). All graphs show the mean ± SEM with *P < 0.05, **P < 0.01, ***P < 0.001, ****P < 0.0001. For unpaired comparisons, data were analyzed using unpaired *t* tests. For paired comparisons, data were analyzed using paired *t* tests.

