## Supplementray Figures 1-7 for "Itk deficiency reveals essential roles for IL-2 for metabolic reprogramming, effector function and global CD4^+^ T-cell activation"

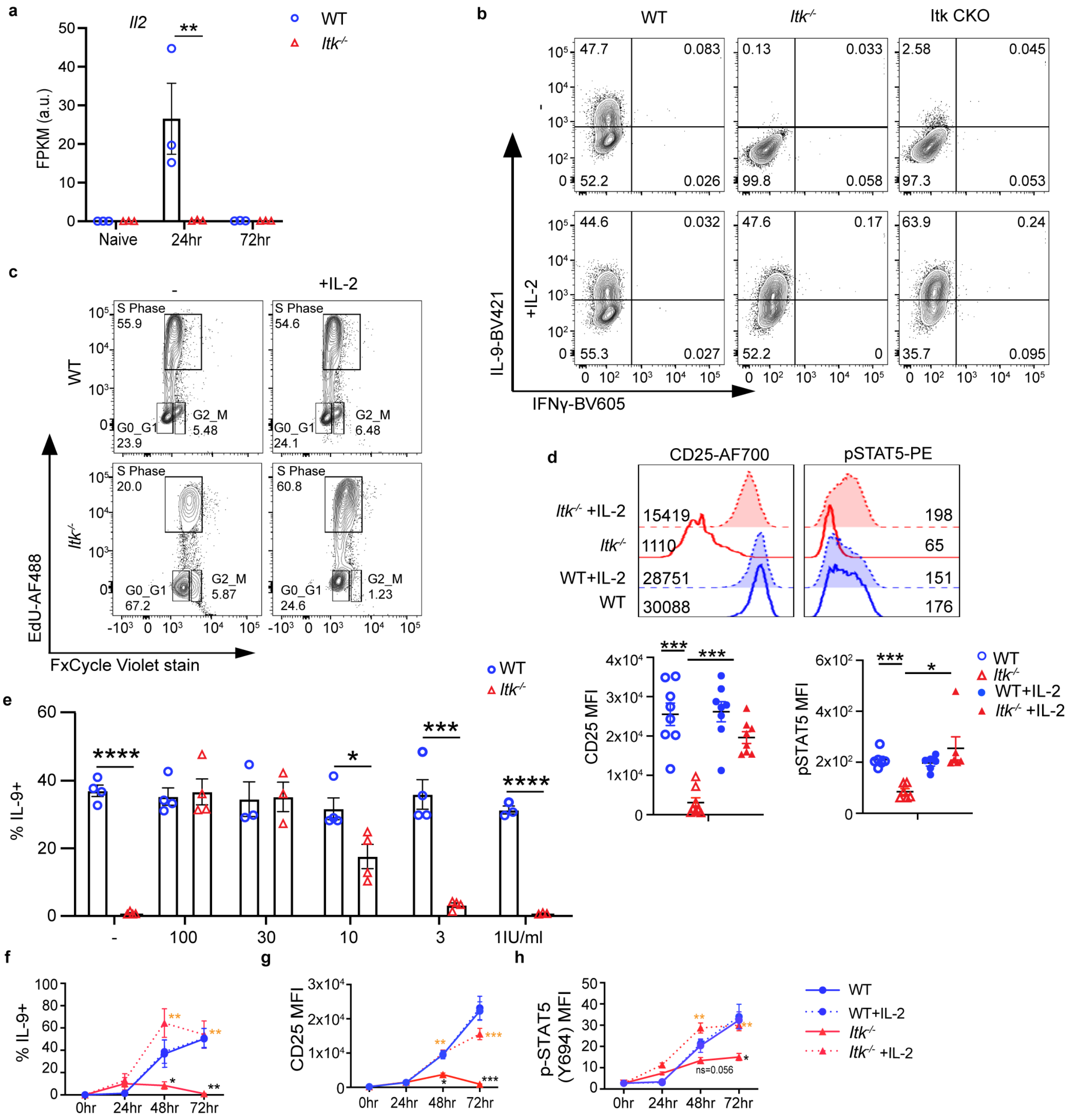


**Supplementary Figure 1: Characterization of defects in Itk-deficient $CD4^+$ Th9 cells.**

(a) Histograms showing FPKM values, from RNA-seq data, of *Il2* in WT and Itk-deficient Th9-polarized live $CD4^+$ T cells at indicated time points (n = 3). (b) Representative flow cytometry plots showing IL-9 staining in WT, Itk-deficient and Itk CKO ($Itk^{fl/fl}$ CD2-Cre) Th9-polarized live $CD4^+$ T cells. (c) Representative flow cytometry plots showing percentage of

Th9-polarized live $CD4^{+}$ T cells in S, G2/M and G0/G1 phase of cell cycle. (d) Top: Representative flow plots showing MFI of CD25 and pSTAT5 in Th9-polarized live $CD4^{+}$ T cells grown in the presence or absence of hIL-2. Below: Histograms showing MFI of CD25 and pSTAT5 in Th9-polarized live $CD4^{+}$ T cells. n = 8 for each group, from 8 independent experiments. (e) Histograms showing IL-9 expression with various doses of IL-2 of Th9-polarized live $CD4^{+}$ T cells. n = 4 for each group, from 4 independent experiments. (f-h) Time course of IL-9 expression (%IL-9+) (f); (g) MFI of CD25 or (h) MFI of pSTAT5 in WT and Itk-deficient live $CD4^{+}$ T cells (+/-IL-2) during Th9 differentiation (0, 24, 48, and 72 h), measured by flow cytometry. (f-h) n = 4–5 for each group, from four to five independent experiments. For (f-h) statistical comparisons were made between WT and Itk-deficient cells at 48 and 72hr (significance is marked with *); and between Itk-deficient +IL-2 and Itk-deficient cells at 48 and 72hr (significance marked with orange *). Statistical comparisons were made using normal unpaired T tests. $*P < 0.05$, $**P < 0.01$, $***P < 0.001$, $****P < 0.0001$.

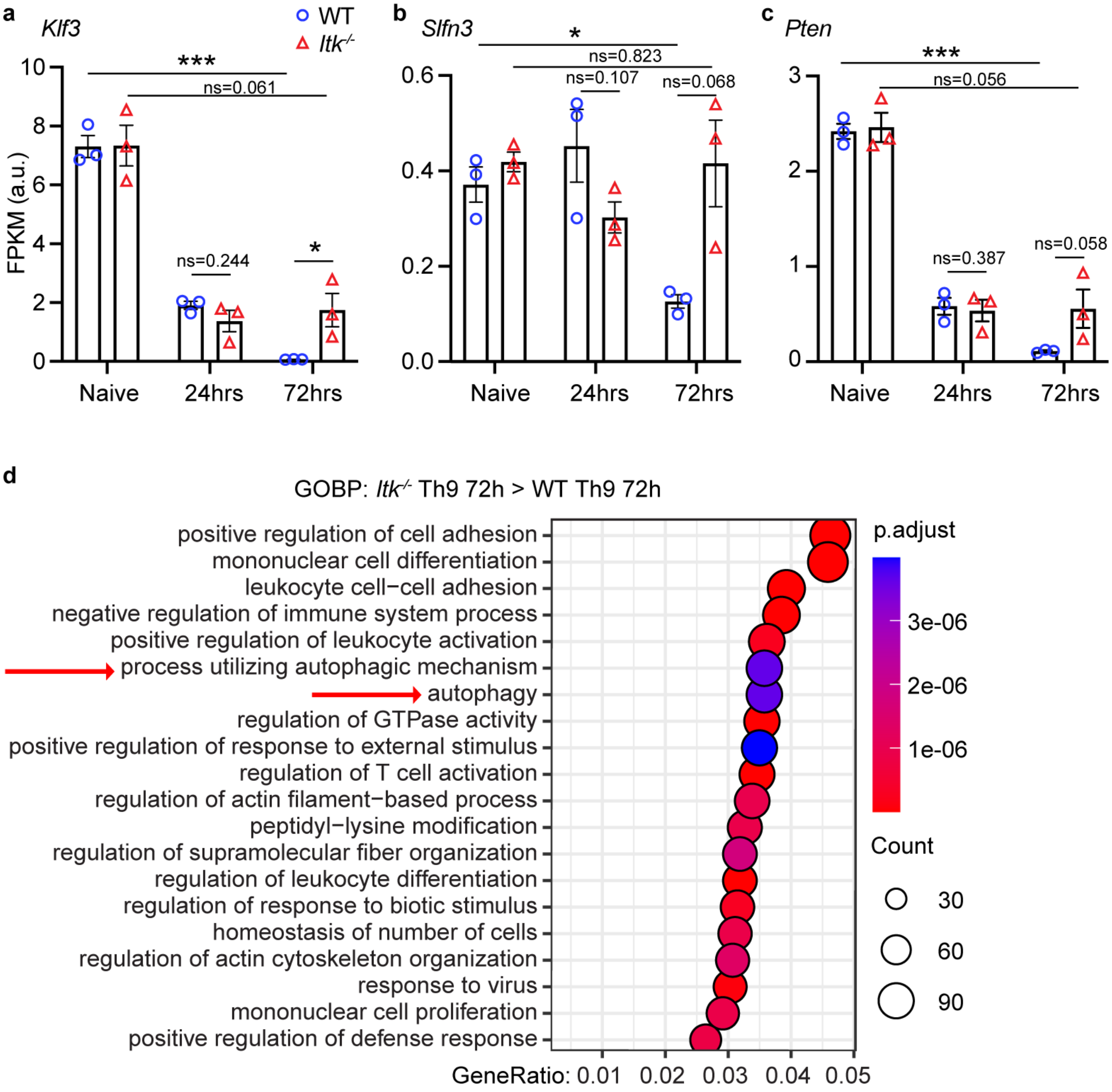


**Supplementary Figure 2: Increased expression of genes associated with quiescence and autophagic pathways in Itk-deficient Th9 cells.**

(a) to (d) Naïve CD4 T cells from WT and $Itk^{-/-}$ mice were polarized under Th9 conditions (+/- IL-2) and evaluated by RNA-seq at 0, 24 and 72 h +/- IL-2 (n = 3). (a) - (c) Histograms showing FPKM values, from RNA-seq data, of quiescent associated genes *Klf3, Slfn3*, and *Pten* in Th9-polarized live $CD4^{+}$ T cells at indicated time points (n = 3). (d) DEGs that were higher in Itk-deficient versus WT 72 h Th9 cells were used as input for pathway enrichment analysis performed using Gene Ontology Biological Process (GO BP) database. The top 20 enriched pathways are shown here. Autophagy processes are highlighted by red arrows. Statistical comparisons were made using ratio paired T tests. $*P < 0.05$, $**P < 0.01$, $***P < 0.001$.

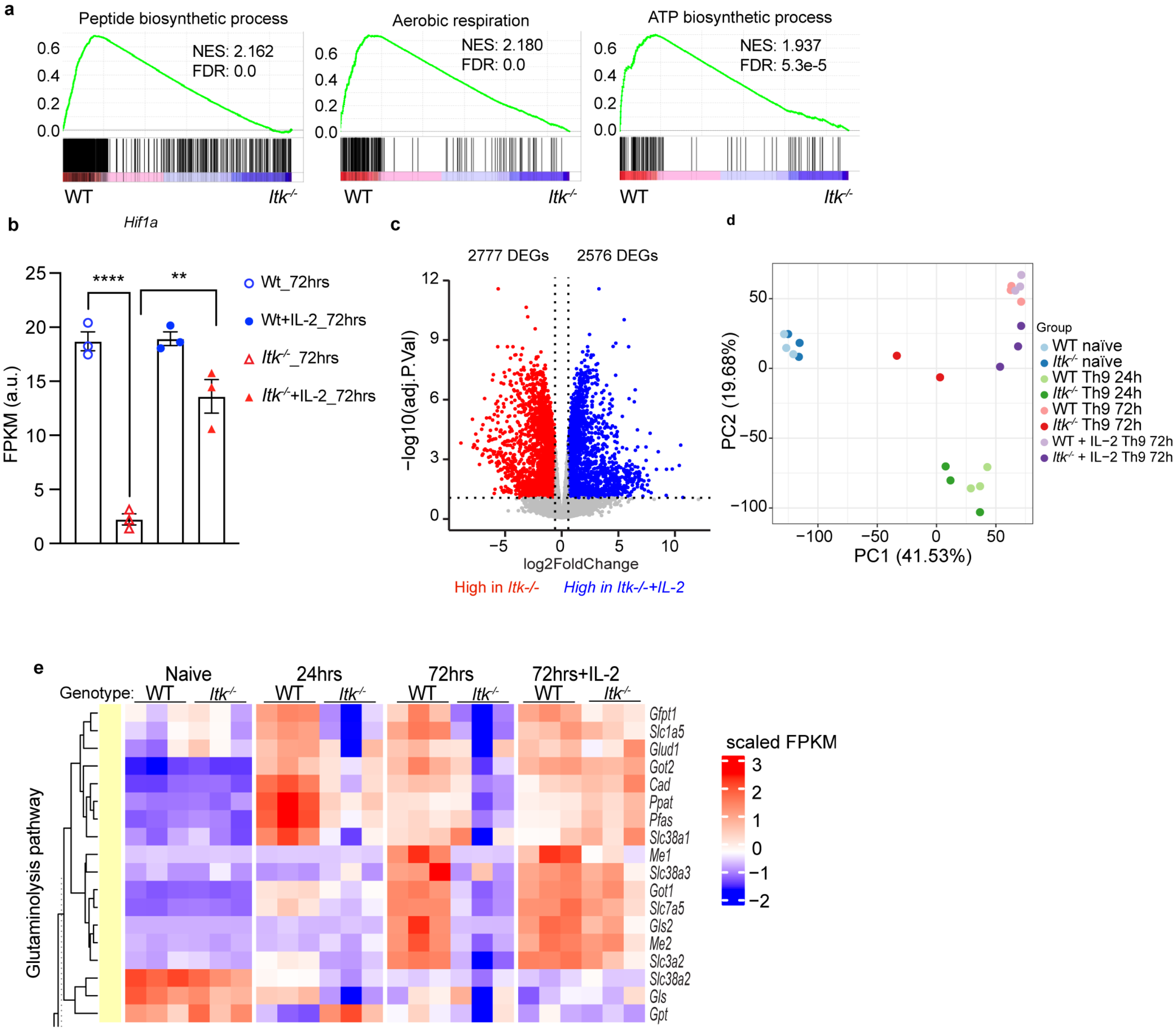


**Supplementary Figure 3: Altered expression of genes involved in metabolism in T cells in Itk-deficient Th9 cells.**

(a) DEGs that were higher in WT versus Itk-deficient 72 h Th9 cells were used as input to look for enriched pathways using Gene Set Enrichment Analysis (GSEA). Three representative pathways are shown. (b) Histograms showing FPKM values, from RNA-seq data, of *Hif1a* in Th9-polarized live $CD4^{+}$ T cells (n = 3). (c) Volcano plot showing DEGs, that are higher in Itk-deficient +IL-2 versus Itk-deficient 72 h Th9 cells. Blue: DEGs higher in Itk-deficient Th9 cells +IL-2; Red: DEGs higher in Itk-deficient Th9 cells. (d) PCA plot from RNA-seq data showing the major patterns of variation between the indicated groups of samples. The naïve samples cluster together (in blue), as well as all the 24 h samples (in green). The WT 72 h samples (+/-IL-2) also cluster together (in pink and mauve), the Itk-deficient 72 h samples (in red) cluster distinctly from their WT 72 h counterparts. Itk-deficient + IL-2 72 h samples (in purple) cluster closer to the WT 72 h samples. (e) Heatmap (scaled FPKM) showing expression of metabolic genes from glutaminolysis pathway in WT and Itk-deficient live CD4+ T cells (+/-IL-2) during Th9 differentiation (naive, 24 and 72 h) (n=3). Statistical comparisons were made using normal unpaired T tests. $**P < 0.01$, $****P < 0.0001$.

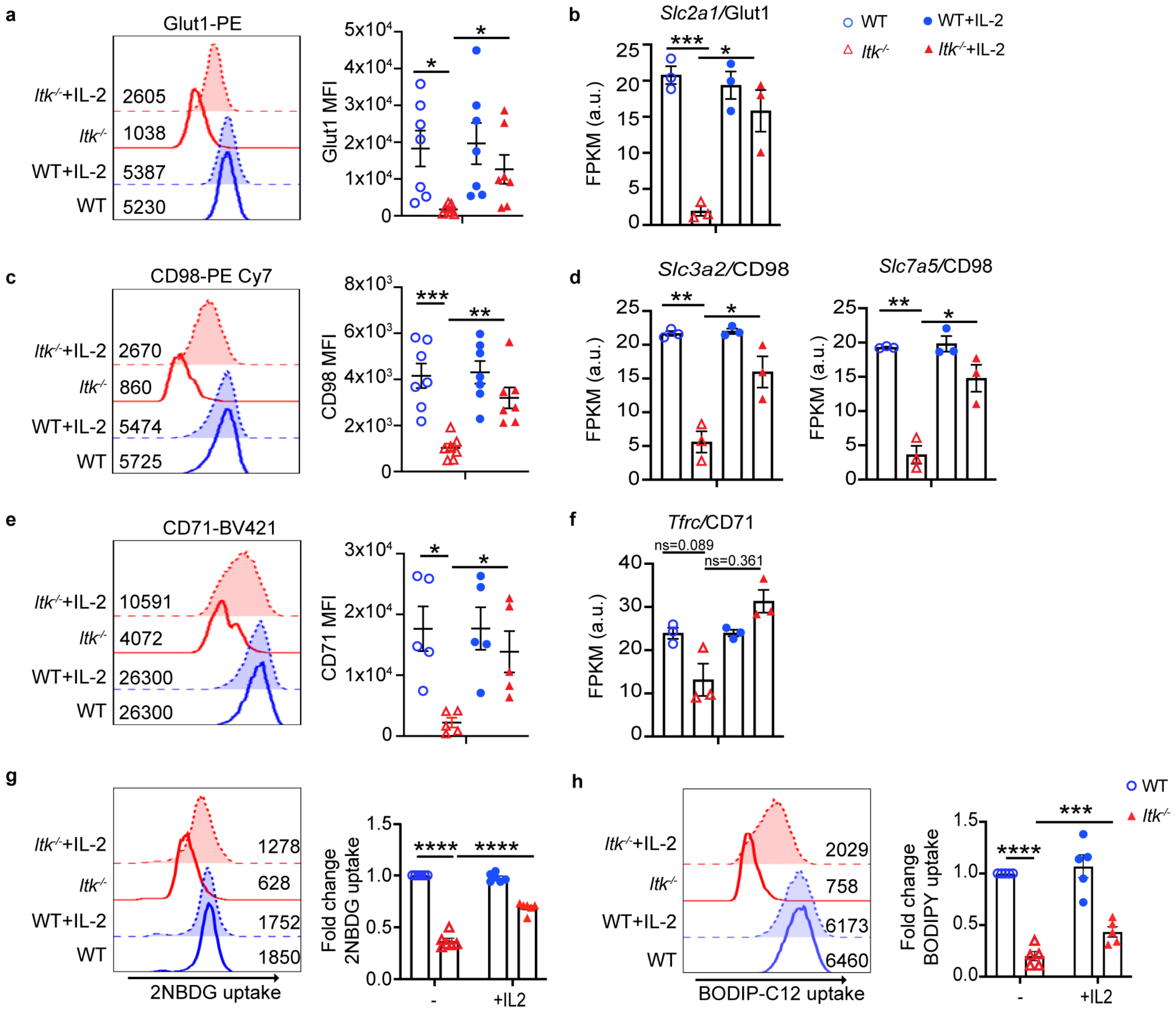


**Supplementary Figure 4: Expression of nutrient transporters is improved by IL-2 in Itk-deficient Th9 cells.**

Naïve $CD4^+$ T cells from WT and Itk-deficient mice were polarized under Th9 conditions (+/- IL-2) for 72 h. (a), (c), (e) Left: Representative flow cytometry plots showing MFI of total Glut1, CD98 and CD71 staining in Th9-polarized live $CD4^+$ T cells. Right: Summary histograms showing MFI of total Glut1, CD98 and CD71in Th9-polarized live $CD4^+$ T cells. n = 5-7 for each group, from 5-7 independent experiments. (b), (d), (f) Histograms showing FPKM values, from RNA-seq data, of nutrient transporter genes *Slc2a1*, *Slc3a2, Slc7a5* and *Tfrc* in indicated Th9-polarized live $CD4^+$ T cells after 72h culture (n = 3). (g) Representative flow cytometry plots showing uptake of 2NBDG in Th9-polarized live $CD4^+$ T cells. Right: Summary histogram showing fold change of 2NBDG uptake. Fold change was calculated by normalizing MFIs to WT without IL-2 condition. n = 6 for each group, from 6 independent experiments. (h) Representative flow cytometry plots showing binding of BODIPY-C12, in Th9-polarized live $CD4^+$ T cells. Right: Histogram showing fold change of BODIPY-C12 uptake. Fold change was calculated by normalizing MFIs to WT without IL-2 condition. n = 5 for each group, from 5 independent experiments. Statistical comparisons were made using normal unpaired T tests. $*P < 0.05$, $**P < 0.01$, $***P < 0.001$, $****P < 0.0001$.

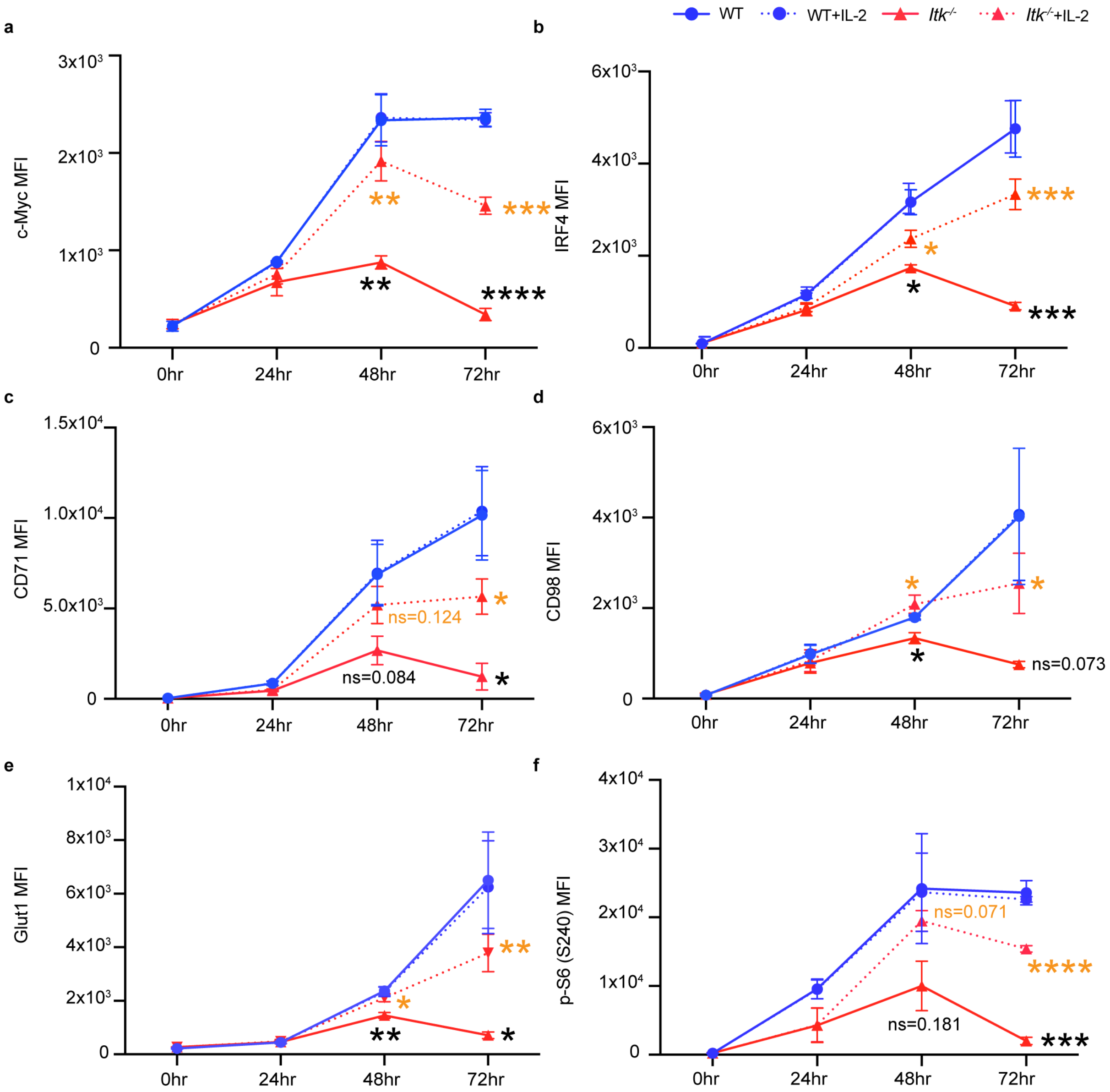


**Supplementary Figure 5: Itk-deficient cells initially resemble WT cells but fail to amplify and maintain activation markers.**

(a-f) Time course of MFI of (a) cMyc, (b) IRF4, (c) CD71, (d) CD98, (e) total Glut1, and (f) p-S6 (S240) in WT and Itk-deficient live CD4+ T cells (+/-IL-2) during Th9 differentiation (0, 24, 48, and 72 h), measured by flow cytometry. (a-f) n = 4–5 for each group, from four to five independent experiments. Statistical comparisons were made using normal unpaired T tests comparing WT and Itk-deficient cells at 48 and 72hr (significance is marked with black *); and comparing Itk-deficient +IL-2 and Itk-deficient cells at 48 and 72hr (significance marked with orange *). *$P < 0.05$, **$P < 0.01$, ***$P < 0.001$, ****$P < 0.0001$.

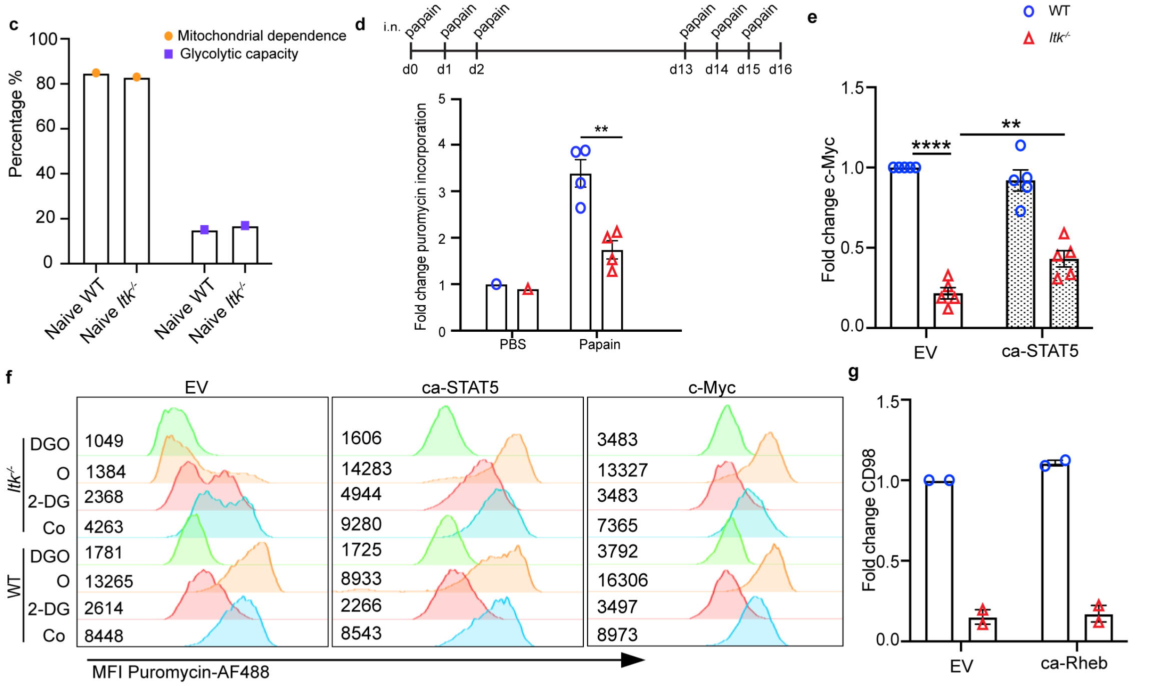


**Supplementary Figure 6: Enrichment of protein synthesis and ribosomal biogenesis pathways in Itk-deficient Th9 cells with addition of IL-2.**

(a) DEGs that were higher in Itk-deficient +IL-2 versus Itk-deficient 72 h Th9 cells, from RNA-Seq data, were used as input for pathway enrichment analysis performed using GSEA Gene Ontology Biological Process (GO BP) database. The top 20 enriched pathways are shown here. Pathways affecting protein translation are highlighted by a red arrow. (b) Flow cytometry plot showing MFI of O-Propargyl-Puromycin (OPP) incorporation in naive WT and Itk-deficient live CD4+ T cells. Assay was performed by treating the cells with or without inhibitors (Co: Control: no inhibitors; 2-DG: 2-Deoxyglucose; O: Oligomycin; DGO: both 2-Deoxy glucose and Oligomycin) for 15 min, followed by 30 min incubation with OPP reagent at 37 °C. (c) Histogram showing mitochondrial dependence and glycolytic capacity of WT naïve and Itk-deficient naïve live $CD4^+$ T cells (n=1). (d) Mice were sensitized intranasally with PBS or papain (40 µg in 20 µl on days 0, 1, 2, 13, 14, and 15) and lungs examined 24 h after last sensitization. Experimental outline shown. Summary histogram showing fold change of puromycin incorporation for live $CD44^+$ $CD4^+$ T cells from WT and Itk-deficient mice. Data is representative of one independent experiment with n = 1–4 for each group. (e) Naïve $CD4^+$ T cells from WT and Itk-deficient mice were differentiated under Th9 conditions. 18 h after activation the cells were transduced with retrovirus containing an empty vector (EV), or constitutively active STAT5 (ca-STAT5). Cells were analyzed at the end of 72 h. Histogram summarizing flow cytometry showing fold change of c-Myc in Th9-polarized live $CD4^+$ T cells. Fold change was calculated by normalizing MFIs to WT EV condition. n = 5 for each group, from 5 independent experiments. (f) Representative histogram of SCENITH metabolic assay for Th9-polarized live $CD4^+$ T cells from WT and Itk-deficient mice transduced with EV, ca-STAT5 and c-Myc showing MFI of puromycin incorporation in the presence or absence of inhibitors (as in (b)). Itk-deficient cells transduced with ca-STAT5 and c-Myc show improved protein synthesis rate and are more dependent on glycolysis. (g) Naïve $CD4^+$ T cells from WT and Itk-deficient mice were differentiated under Th9 conditions. 18 h after activation the cells were transduced with retrovirus containing an empty vector (EV), or constitutively active Rheb (ca-Rheb). Cells were analyzed at the end of 72 h. Histogram summarizing flow cytometry showing fold change of CD98 in Th9-polarized live $CD4^+$ T cells. Fold change was calculated by normalizing MFIs to WT EV condition. n = 2 for each group, from 2 independent experiments. Statistical comparisons were made using normal unpaired T tests. $*P < 0.05$, $**P < 0.01$, $***P < 0.001$, $****P < 0.0001$.

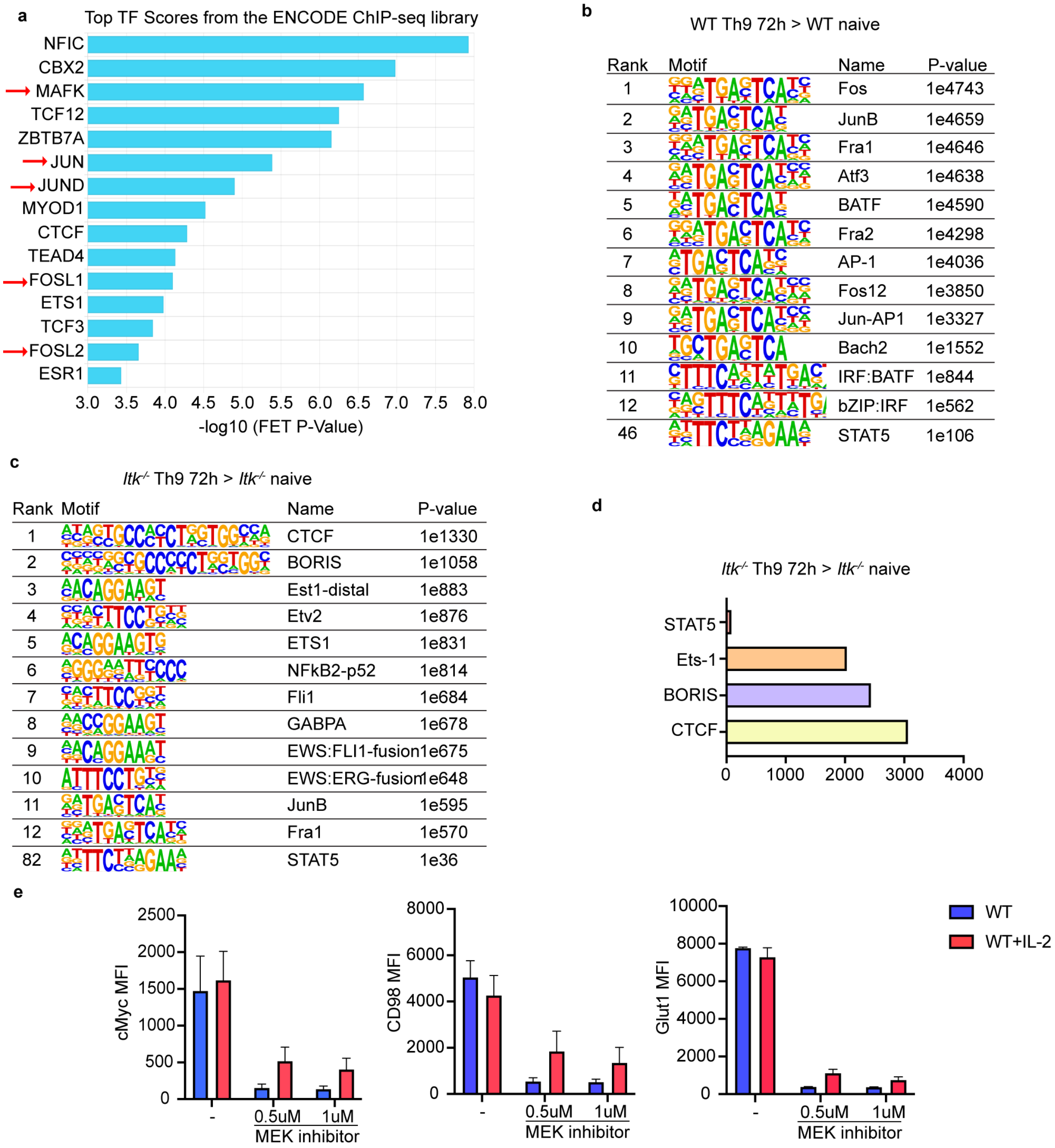



**b**

WT Th9 72h > WT naive

| Rank | Motif | Name | P-value |
| --- | --- | --- | --- |
| 1 | | Fos | 1e4743 |
| 2 | | JunB | 1e4659 |
| 3 | | Fra1 | 1e4646 |
| 4 | | Atf3 | 1e4638 |
| 5 | | BATF | 1e4590 |
| 6 | | Fra2 | 1e4298 |
| 7 | | AP-1 | 1e4036 |
| 8 | | Fos12 | 1e3850 |
| 9 | | Jun-AP1 | 1e3327 |
| 10 | | Bach2 | 1e1552 |
| 11 | | IRF:BATF | 1e844 |
| 12 | | bZIP:IRF | 1e562 |
| 46 | | STAT5 | 1e106 |

**c**

$Itk^{-/-}$ Th9 72h > $Itk^{-/-}$ naive

| Rank | Motif | Name | P-value |
| --- | --- | --- | --- |
| 1 | | CTCF | 1e1330 |
| 2 | | BORIS | 1e1058 |
| 3 | | Est1-distal | 1e883 |
| 4 | | Etv2 | 1e876 |
| 5 | | ETS1 | 1e831 |
| 6 | | NFkB2-p52 | 1e814 |
| 7 | | Fli1 | 1e684 |
| 8 | | GABPA | 1e678 |
| 9 | | EWS:FLI1-fusion | 1e675 |
| 10 | | EWS:ERG-fusion | 1e648 |
| 11 | | JunB | 1e595 |
| 12 | | Fra1 | 1e570 |
| 82 | | STAT5 | 1e36 |



**Supplementary Figure 7: Differentially accessible chromatin peaks in Itk-deficient Th9 cells are associated with AP-1 family-members.**

(a) DEGs that were higher in WT versus Itk-deficient 72 h Th9 cells, from RNA-Seq data, were used as input for ChEA3 transcription factor (TF) enrichment analyses. The top 15 predicted TFs are shown here. AP-1 family members are highlighted by red arrows. (b-c) Top

DNA-binding motifs and STAT5-binding motif enrichment in differentially accessible regions (DAR) of chromatin as determined by ATAC-seq. Known transcription factor binding motifs in DARs were identified by HOMER analysis, adjusted P values shown. (b) WT 72 h versus WT naïve, (c) Itk-deficient 72 h versus Itk-deficient naive, Adjusted p values for top 12 DNA-binding motifs and STAT5 motif are shown. (d) Adjusted P values of the top 3 motifs along with STAT5 motif in Itk-deficient 72 h Th9 versus naïve derived from HOMER motif analysis, plotted using -log p value. The top 3 overrepresented motifs are not AP-1 family members. (e) Summary histogram showing MFI of c-Myc (left); MFI of CD98 (middle); MFI of total Glut1 (right) in $CD4^+$ T cells from WT mice treated or untreated with MEK inhibitor in presence or absence of IL-2. Data is representative of two independent experiments with n = 2 for each group.
